# Mast cell degranulation is an all-or-nothing decision shaped by an intrinsic activation bias

**DOI:** 10.64898/2026.12.11.772851

**Authors:** A Österlein-Kück, A Hauser, C Kania, T von Nethen, J Berger, T Kersgens, M Huber, M Kuhny

## Abstract

**Background:** Mast cell degranulation drives allergic effector responses but is conventionally measured in bulk, obscuring single-cell behavior. Whether individual mast cells respond proportionally to antigen dose or commit to a binary all-or-nothing event remains unresolved. We therefore investigated whether FcεRI-mediated degranulation is graded or binary at the single-cell level.

**Methods:** Sequential FcεRI stimulation combined with single-cell flow cytometry of LAMP-1 and CD63 was used to track degranulation events. Findings were validated in murine bone marrow–derived, peritoneal, and CD34^+^-derived primary human mast cells.

**Results:** FcεRI engagement triggered a binary degranulation decision: mast cells either degranulated fully ("releasers") or not at all ("non-releasers"), with the antigen dose modulating the frequency of releasers, but not the per-cell magnitude. While both populations retained equal FcεRI engagement, ERK1/2 phosphorylation, and basic cytokine production competence, releasers showed elevated Ca^2+^ mobilization and enlarged ER stores. Pharmacological inhibition of BTK or PI3K selectively reduced the releaser fraction without affecting per-cell degranulation magnitude. This binary response was conserved in primary human mast cells. Sequential stimulation revealed a cell-intrinsic activation bias where the frequency of cells degranulating both times significantly exceeded the stochastic expectation of independent degranulation decisions.

**Conclusions:** A cell-intrinsic activation bias determines whether individual mast cells cross a digital degranulation threshold. This reconciles graded population responses with binary single-cell decisions and may underlie individual variability in allergic disease, including responses captured by the mast cell activation test.

## Introduction

Mast cells (MCs) are tissue-resident immune cells of hematopoietic origin that occupy strategic positions at barrier sites, including the skin, gut, and respiratory tract (1). Among their diverse effector functions, the rapid exocytosis of preformed granule contents, e.g., histamine and proteases (2) constitutes the defining immediate response to activation via the high-affinity IgE receptor FcεRI (3). This degranulation response is the primary cellular event underlying immediate hypersensitivity reactions, from localized inflammation to systemic anaphylaxis.

The relationship between antigen dose and MC degranulation has been studied for decades using enzymatic assays quantifying the release of β-hexosaminidase or histamine (4, 5). These measurements produce the characteristic bell-shaped dose–response curve that defines sub-optimal, optimal, and supra-optimal antigen concentrations (6). Because such bulk assays yield population-level averages, they have shaped the perception that individual MCs modulate the extent of their degranulation proportionally to stimulus strength.

However, population-level measurements cannot resolve whether individual MCs scale their degranulation response. A digital, all-or-none degranulation has been described in rat peritoneal MCs stimulated with Ca^2+^ and GTPγS or with ionomycin (7). Flow cytometric detection of externalized degranulation markers like LAMP-1 and CD63 (8, 9) provides the necessary single-cell resolution. More recently, Joulia et al. reported that the strength of FcεRI stimulation determines the number of degranulating human MCs, not the per-cell magnitude (10). Yet these observations have had little impact on how degranulation is displayed and interpreted. Flow cytometric data continue to be reported as marker-positive frequencies or MFIs and described as graded “expression” or “level of degranulation” (11–13). Moreover, it remains unclear why, under identical stimulation, some MCs commit to the degranulation process while others do not.

This raises the central question of whether the bifurcation into degranulating (“releasers”) and non-degranulating (“non-releasers”) MCs is the result of an ad-hoc decision, independently determined at each stimulation, or whether it reflects a stable, cell-intrinsic trait that biases individual MCs toward or against crossing the degranulation threshold.

Here, we show that MC degranulation is a binary single-cell decision, resulting in two distinct subpopulations: cells that commit to degranulation and cells that do not, henceforth “releasers” and “non-releasers”, respectively. Individual MCs differ in their propensity to cross a set degranulation threshold upon FcεRI engagement. This propensity is not randomly assigned at each stimulation but is the consequence of a pre-exisiting, cell-intrinsic bias. To test this, we combine flow cytometry–based single-cell tracking of degranulation markers with a sequential stimulation strategy for retrospective identification of prior degranulation events. We further probe the signaling basis of the releaser–non-releaser bifurcation by examining intracellular Ca^2+^ mobilization, ER Ca^2+^ store capacity, and NFAT nuclear localization, and assess the contribution of BTK and PI3K using pharmacological inhibition (14-16, Zorn et al., 2018 #60536). We validate our findings in *ex vivo* peritoneal MCs and in human MCs derived from CD34^+^ precursors, thus establishing the digital regulation of MC degranulation as a general concept.

Understanding the mechanistic basis of MC degranulation heterogeneity has implications that extend beyond basic cell biology. This is particularly relevant for functional diagnostic assays such as the mast cell activation test (MAT), which quantifies the frequency of responding cells rather than mediator output (11). If the frequency of degranulating MCs is the consequence of a cell-intrinsic predisposition rather than stimulus strength alone, this predisposition may contribute to why patients with comparable levels of specific IgE differ in clinical reactivity, a distinction that the MAT appears to capture (11, 13).

## Results

### Degranulation of MCs is an all-or-nothing type response

The degranulation process is a hallmark of the MC response to stimulation via the FcεRI. Several methods are available to track and quantify degranulation. Thus, the detection of granule-stored β-hexosaminidase by an enzymatic assay has led to the definition of sub-optimal, optimal, and supra-optimal antigen concentrations, which shape the iconic, bell-shaped antigen dose response curve of MCs (Figure 1A) (6). Other surrogate markers for degranulation are externalized LAMP-1 and/or CD63. Indeed, tracking either of these markers yields the same dose–response characteristic as the β-hexosaminidase assay as well as the same numerical values when comparing the % β-hexosaminidase release vs the frequency of either LAMP-1^+^ or CD63^+^ cells. (Figure 1B). From these results we conclude that both enzymatic and FACS-based assays are equally suitable to assess degranulation of MCs.

**Figure 1:**
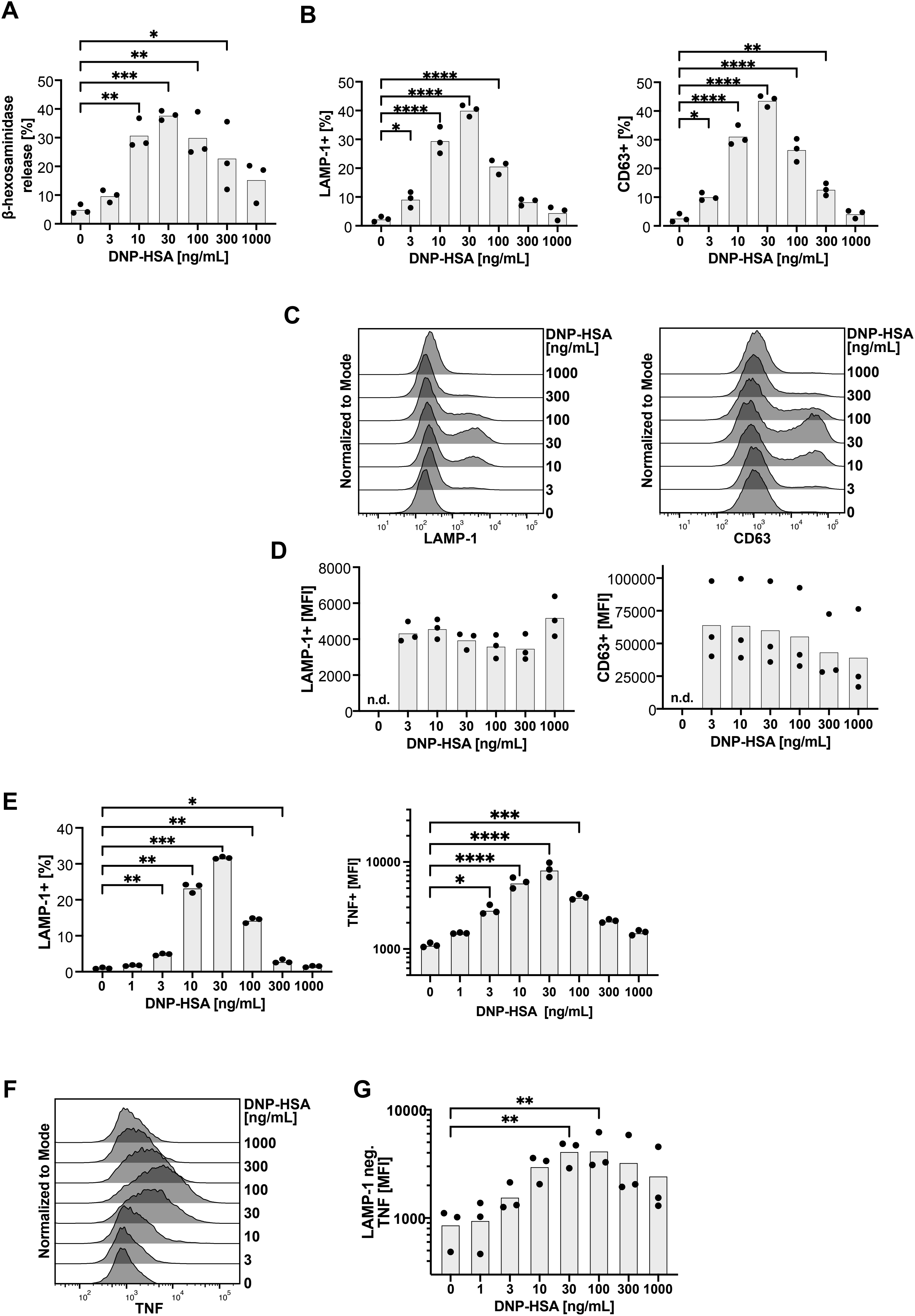
Mast cell degranulation follows an all-or-nothing response pattern. **(A–D)** WT BMMCs were sensitized overnight with antigen-specific IgE (clone SPE-7, anti-DNP-HSA) and stimulated for 20 min with the indicated antigen concentrations (n=3). Shown are (A) the relative release of β-hexosaminidase and (B) the percentage of LAMP-1^+^ or CD63^+^ cells, both as population-level averages. **(C)** Representative histograms showing surface LAMP-1 and CD63 staining. **(D)** Mean fluorescence intensity (MFI) of gated LAMP-1^+^ and CD63^+^ cells. MFI values for unstimulated condition were set to 0 to exclude false-positive signals. **(E–G)** BMMCs were sensitized with IgE and stimulated as above, in the presence of an anti-LAMP-1 antibody and Brefeldin A to block cytokine secretion. After 4 h, cells were intracellularly stained for TNF. **(E)** Percentage of LAMP-1^+^ cells and MFI of anti-TNF staining (population averages). **(F)** Representative histogram overlay of intracellular TNF staining. **(G)** MFI of TNF staining in LAMP-1^−^ cells (population averages). n.d.: not displayed. Statistical analysis: Two-way ANOVA with multiple comparisons (post hoc test). Only statistically significant comparisons are indicated.

The single-cell resolution of FACS-based assays revealed important details about the activation characteristics of MCs. Both the histogram view of LAMP-1 or CD63 staining (Figure 1C) and the population view (Figure S1A) show the emergence of a distinct secondary population of LAMP-1^+^ CD63^+^ cells, indicating that only a proportion of the stimulated MCs degranulate (releasers) while another population (non-releasers) does not. Importantly, titration of the antigen modulates the number of releasers but not the mean fluorescence intensity (MFI) of the LAMP-1^+^ CD63^+^ releasers (Figure 1D). These data indicate that the degranulation process follows a digital pattern where the strength of the stimulus determines the number of cells that become releasers. Yet, the magnitude of the degranulation per cell is not modulated by the stimulation but once committed, seems to occur within set limits. Thus, we refer to this mode of activation as an all-or-nothing response.

Stimulation via the FcεRI does not only induce immediate responses like degranulation but also elicits the *de novo* synthesis of pro-inflammatory cytokines. To assess whether cytokine production is subject to the same all-or-nothing response pattern, BMMCs are challenged with antigen in the presence of anti-LAMP-1 antibodies. After 4 h, the cells are probed for TNF production. As expected, both degranulation and TNF production reproduce the bell-shaped dose–response curve (Figure 1E). Unlike degranulation, antigen-induced TNF production seems to occur in a linear correlation with the amount of stimulus (Figure 1F). This is especially true for LAMP-1^-^ non-releasers, which show significant changes in TNF production in relation to the amount of antigen (Figure 1G). However, LAMP-1^+^ releasers are exclusively composed of cells that contain the highest amount of TNF (Figure S1B). While degranulation seems to be strictly controlled by a digital response mechanism, TNF production is subject to a linear regulation, which might be overruled by a digital response once the cells have committed to become releasers.

### Non-releasers are fully functional MCs

One of the first questions is whether the stimulation efficiency is similar for all cells in the test tube. Several factors need to be considered here: i) Spatiotemporal misalignment of the stimulation as it may occur when the application of the stimulus creates a concentration and timing gradient within the cell suspension. To address this, the stimuli are added in a volume that constitutes at least 1/5^th^ of the final volume to ensure nearly instant distribution. ii) Equal loading of the FcεRI with antigen-specific IgE. Assessing the intensity of anti-IgE staining on overnight-sensitized BMMCs showed no unequal distribution of IgE on MCs in the cell suspension and consistent levels of IgE loading across several independent cell cultures (Figure S2A). iii) Reactivity of MCs in an unsynchronized culture may account for the inability of a subpopulation of the cells to fully respond. To test this, MCs were stimulated via TLR4 with LPS. Stimulation via the Toll-IL-1-family receptors does not lead to degranulation in murine BMMCs but is a strong inducer of TNF production. As expected, TNF production increased with rising LPS concentrations. Importantly, there are no secondary populations emerging, indicating that all cells in the test volume were equally able to mount a cellular response (Figure S2B+C). iv) Unequal engagement of signaling pathways downstream of the FcεRI. Probing for the activation of the MAPKs ERK1/2 at single-cell resolution showed no indication of bifurcation 1 min and 5 min post stimulation (Figure S2D+E). This strongly suggests that engagement of the FcεRI and of the downstream signaling pathways was indistinguishable between prospect releasers and non-releasers. This indicates that all mast cells in a test volume are equally stimulated and equally capable of mounting a cellular response that is not subject to the all-or-nothing regulation.

### A cell-intrinsic bias determines the reactivity of individual MCs

The observation that mast cell degranulation follows an all-or-nothing pattern raises the question of how this bifurcation is regulated. In cell culture, mast cells are exposed to shared stimuli and paracrine signals, suggesting that degranulation could be determined *ad hoc* by intercellular communication. Alternatively, individual mast cells may differ intrinsically in their activation threshold, resulting in a cell-intrinsic bias that predisposes some cells to degranulate while others do not. To distinguish between these possibilities, we exploited the fact that fluorophore-conjugated anti-LAMP-1 antibodies remain detectable for several days after degranulation. This property allows retrospective tracing of mast cells that have degranulated during a given stimulation, even after they have returned to a resting state.

Using this approach, IgE-sensitized BMMCs were subjected to two sequential FcεRI-mediated stimulations separated by a recovery phase, and degranulation events at day 1 and day 2 were tracked at the single-cell level by differential anti-LAMP-1 labeling (Figure 2A). At the population level, the overall fraction of degranulating cells varied between the two stimulation rounds, with the second stimulation frequently inducing equal or higher levels of degranulation (Figure 2B). However, single-cell analysis revealed a non-random enrichment of cells that degranulated upon both stimulations relative to cells that degranulated only upon the second stimulation. To formally assess whether this pattern was consistent with stochastic, independent activation decisions, we compared the observed frequencies of sequential degranulation outcomes to the expectations of a null model assuming independence between responses at the two time points (Figure 2C). Across experiments, the observed frequency of cells degranulating upon both stimulations consistently exceeded null model predictions, while the frequency of cells degranulating only upon the second stimulation was correspondingly reduced. This deviation from the null model was further quantified using an enrichment index (EI), which confirmed the statistical significance of the observed bias (Figure S3A). A conceivable caveat of this approach is that the first stimulation itself may imprint a lasting difference between releasers and non-releasers, e.g., through differential internalization of IgE-loaded FcεRI, which could bias the outcome of the second stimulation. However, 24 h after stimulation, surface IgE was reduced in an antigen dose-dependent manner to a comparable extent in releasers and non-releasers at all antigen concentrations that yielded a measurable releaser population (≥ 10 ng/mL; Figure S3B+C). Thus, both populations experienced equivalent receptor engagement and entered the recovery phase with comparable receptor occupancy.

**Figure 2:**
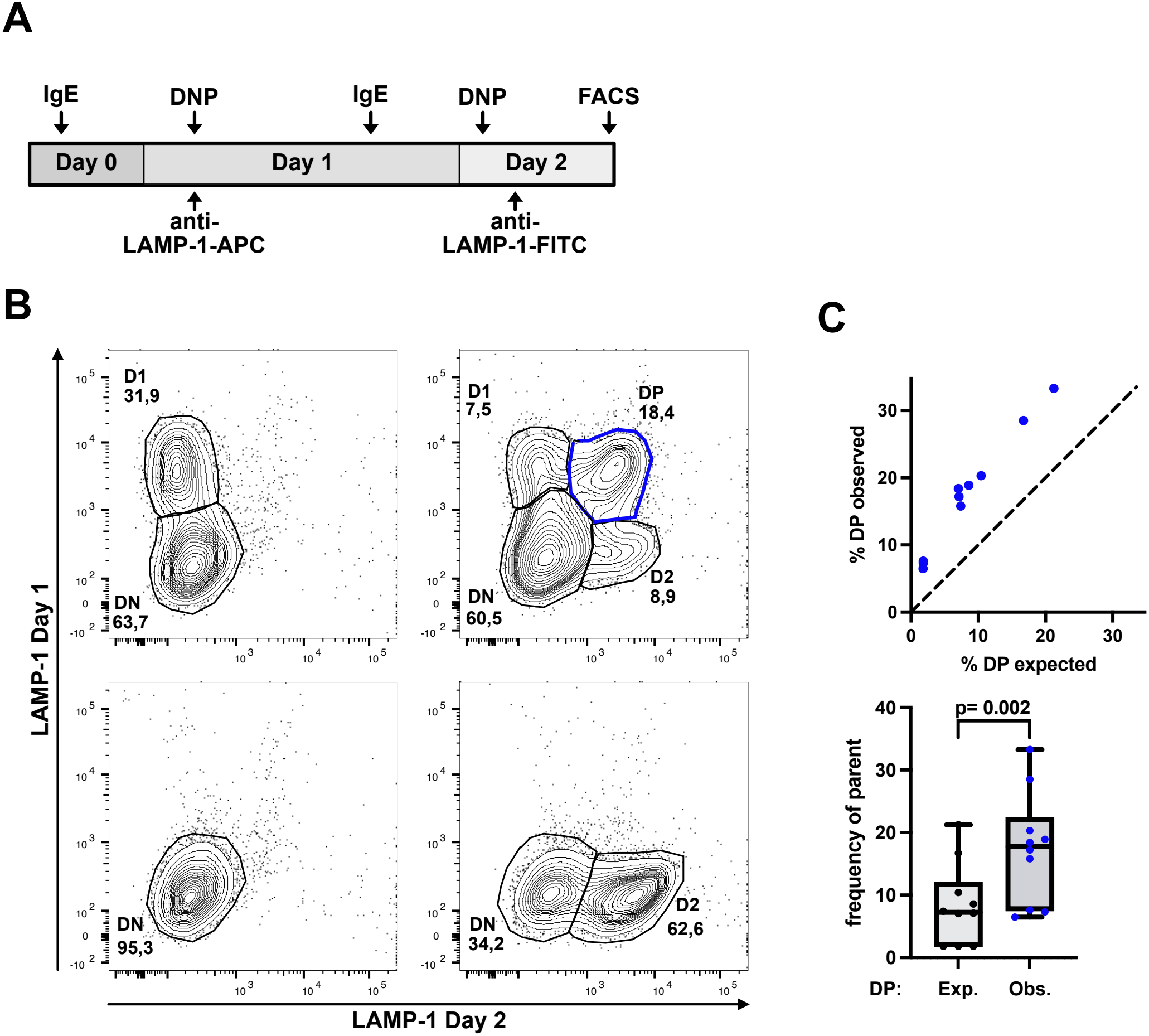
Sequential stimulation reveals a biased recurrence of the releaser phenotype. **(A)** Experimental design for sequential FcεRI-mediated stimulation. WT BMMCs were sensitized overnight with antigen-specific IgE (clone SPE-7, anti-DNP-HSA) and stimulated on day 1 with 30 ng/mL DNP-HSA for 20 min in the presence of anti-LAMP-1–APC antibodies. Stimulus and excess antibodies were washed off, and cells were allowed to rest in complete mast cell culture medium. After a 4 h recovery period, cells were resensitized overnight with SPE-7 IgE and restimulated on day 2 with 30 ng/mL DNP-HSA for 20 min, followed by staining with anti-LAMP-1–FITC and acquisition by flow cytometry. **(B)** Representative data from one experiment performed as described in (A). Anti–LAMP-1–APC staining (day 1) is shown on the y-axis and anti-LAMP-1–FITC staining (day 2) on the x-axis. Gates were defined based on population distribution and contour shape, distinguishing non-releasers (DN), releasers on day 1 (D1), releasers on day 2 (D2), and releasers on both days (DP). **(C)** Scatter plot (top panel) and box plot (bottom panel) of observed frequencies of DP populations are plotted against expected values calculated under the assumption of independent degranulation decisions at day 1 and day 2 (n=10). Statistical significance calculated using a two-tailed Wilcoxon signed-rank test (exact).

Together, these results demonstrate that mast cell degranulation upon repeated FcεRI stimulation is not determined solely by extrinsic cues or stochastic activation. Instead, they support the presence of a cell-intrinsic activation bias that influences the likelihood of individual mast cells to overcome the degranulation threshold at a given antigen concentration.

### Elevated intracellular Ca^2+^ flux correlates with the releaser phenotype

Our above findings suggest that an intrinsic bias determines whether an individual cell overcomes the threshold to become a releaser at a given concentration of antigen. Consequently, we investigated which signaling pathways downstream of the FcεRI are sufficient and required to cross this threshold.

We and others have previously reported that Bruton’s tyrosine kinase (BTK) is required for antigen-mediated MC degranulation (17, 18, Zorn et al., 2018 #60536). Titration of the BTK inhibitor ibrutinib results in a dose-dependent suppression of degranulation as assessed by LAMP-1 surface exposure (Figure 3A). Importantly, inhibition of BTK results in less committed releasers; however, the degree of degranulation per releaser remains unchanged, as evidenced by a dose-dependent decrease in releaser frequency but unaltered fluorescence intensity of anti-LAMP-1 surface staining (Figure 3B).

**Figure 3:**
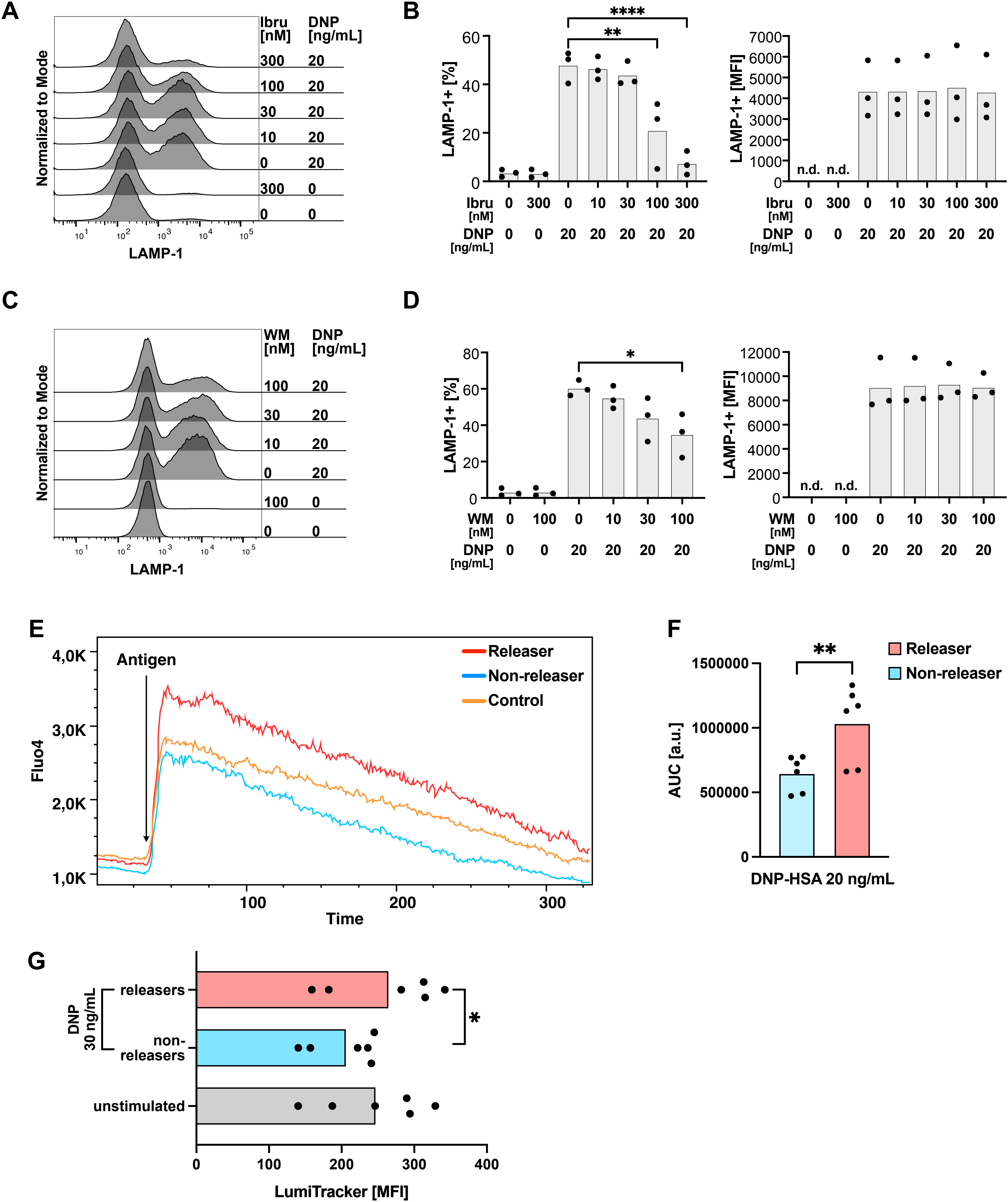
BTK activity and intracellular Ca^2+^ mobilization are required to overcome the intrinsic activation threshold in mast cells. **(A–B)** WT BMMCs were sensitized overnight with antigen-specific IgE (clone SPE-7, anti-DNP-HSA). Ibrutinib (Ibru) was added at the indicated concentrations 30 min prior to stimulation with DNP-HSA for 20 min (n=3). **(A)** Representative histograms of surface LAMP-1 expression. **(B)** Percentage of LAMP-1^+^ cells (left) and MFI of gated LAMP-1^+^ cells (right). MFI values of unstimulated cells were normalized to zero (n.d.). **(C–D)** WT BMMCs were sensitized as above and treated with Wortmannin (WM) prior to stimulation (n=3). **(C)** Representative histograms of surface LAMP-1 expression. **(D)** Percentage of LAMP-1^+^ cells (left) and MFI of gated LAMP-1^+^ cells (right). MFI values of unstimulated cells were normalized to zero (n.d.). **(E–F)** BMMCs were sequentially stimulated as described. During the first stimulation, releasers were labeled with anti-LAMP-1 and anti-CD63 antibodies. After 48 h, cells were loaded with Fluo-4 and restimulated (n=6). **(E)** Representative kinetics of cytoplasmic Ca^2+^ levels. Control: restimulated but unlabeled cells. **(F)** Summary plot of the area under the curve (AUC) calculated from (E). **(G)** CD63^+^ releasers and CD63^−^ non-releasers were sorted 48 h after stimulation and stained with LumiTracker ER Green. Shown is MFI as a population average (n=6). Statistical analysis: Two-way ANOVA with multiple comparisons (post hoc test). Only statistically significant comparisons are indicated.

For activation, BTK may be recruited to the plasma membrane via its Pleckstrin homology (PH) domain, which binds phosphatidylinositol-3,4,5-trisphosphate (PiP_3_), the product of phosphatidylinositol 3-kinase (PI3K). However, we and others have previously shown that inhibition of the PI3K has little impact on the activation of BTK in the context of FcεRI-dependent stimulation. Consequently, inhibition of PI3K by wortmannin mildly reduces the number of releasers (Figure 3C+D). In line with the inhibition of BTK, PI3K activity has no influence on the degree of degranulation per cell (Figure 3D).

The release of free Ca^2+^ from intracellular stores is required for FcεRI-mediated degranulation (14, 19). It has previously been reported that stimulation via the FcεRI induces Ca^2+^ signaling in both non-releasers and releasers (10). Since mobilization of intracellular Ca^2+^ is required for degranulation, we speculated that the magnitude and/or the kinetics of the Ca^2+^ flux differ when comparing non-releasers and releasers. Ca^2+^ signaling occurs almost instantly upon stimulation, while surface exposure of LAMP-1 or CD63 peaks after 20 min. Hence, we exploit the above finding of the cell-intrinsic bias in a series of sequential stimulations. The first is used to distinguish non-releasers from releasers by labeling the latter as LAMP-1^+^ CD63^+^ (Figure S4A). After a recovery phase, resting BMMCs were then restimulated to assess Ca^2+^ mobilization. These experiments revealed an elevated Ca^2+^ flux in releasers when compared to non-releasers (Figure 3E+F). The intracellular Ca^2+^ response is composed of two parts: i) release of intracellular Ca^2+^ stores and ii) the influx of extracellular Ca^2+^.

Titration of EDTA lowers the availability of extracellular Ca^2+^, revealing the initial spike of the release from intracellular endoplasmic reticulum (ER) stores (6, 20). These results reveal an elevated Ca^2+^ flux from intracellular stores (Figure S4B+C). In line with this, ER-tracker shows augmented staining in releasers, indicating a larger ER volume and likely greater Ca^2+^ stores (Figure 3G).

Intracellular Ca^2+^ is not only required for degranulation but also a prerequisite for the activation of nuclear factor of activated T cells (NFAT), which in turn augments NF-κB-dependent TNF production. Thus, CD63^+^ releasers and non-releasers are magnetically separated, and the respective nuclei are isolated and probed for the presence of NFATc1 (Figure S4D–F). In line with the elevated Ca^2+^ mobilization, we observed a tendency of elevated nuclear NFATc1 in releasers when compared to non-releasers (Figure S4D+E).

Taken together, these results show that the activity of PI3K and, more so, BTK are required for MCs to overcome the intrinsic threshold for full degranulation. An augmented capacity for intracellular Ca^2+^ mobilization might favor this transition to a releaser state, resulting in degranulation and elevated TNF production.

### Ex vivo PMCs show the all-or-nothing response pattern

BMMCs represent a well-established model system with known limitations. The maturation state of BMMCs is akin to the premature state of MCs that may be found in the bloodstream while traveling from the bone marrow to their target tissue. As such, the question arises whether the degranulation response of mature MCs also follows an all-or-nothing pattern. To this end, cells from the peritoneal cavity of mice were extracted. About 1% of all cells are mature peritoneal MCs (PMCs). This cell mix is incubated overnight in complete BMMC culture medium containing antigen-specific IgE. These *ex vivo* PMCs (exPMCs) are then stimulated with antigen and subsequently labeled with markers for identification and activation. exPMCs are identified as SSC^med-hi^ Lin^−^ FcεRI^+^ KIT^+^ (Figure S5A+B). Corroborating our findings in BMMCs, stimulation of exPMCs with antigen results in the emergence of the CD63^+^ releaser population. The releaser population increased in number in a dose-dependent manner (Figure 4A+B). Again, the amount of antigen has no influence on the degree of degranulation of each cell (Figure 4C). However, stark morphological changes occur in exPMCs once they become releasers, where the size of the cell bodies is increased while the granularity of the cells is decreased when compared to non-releasers, which in turn resemble unstimulated controls (Figure S5A+B). These changes in cell morphology are not observed in BMMCs (not shown).

**Figure 4:**
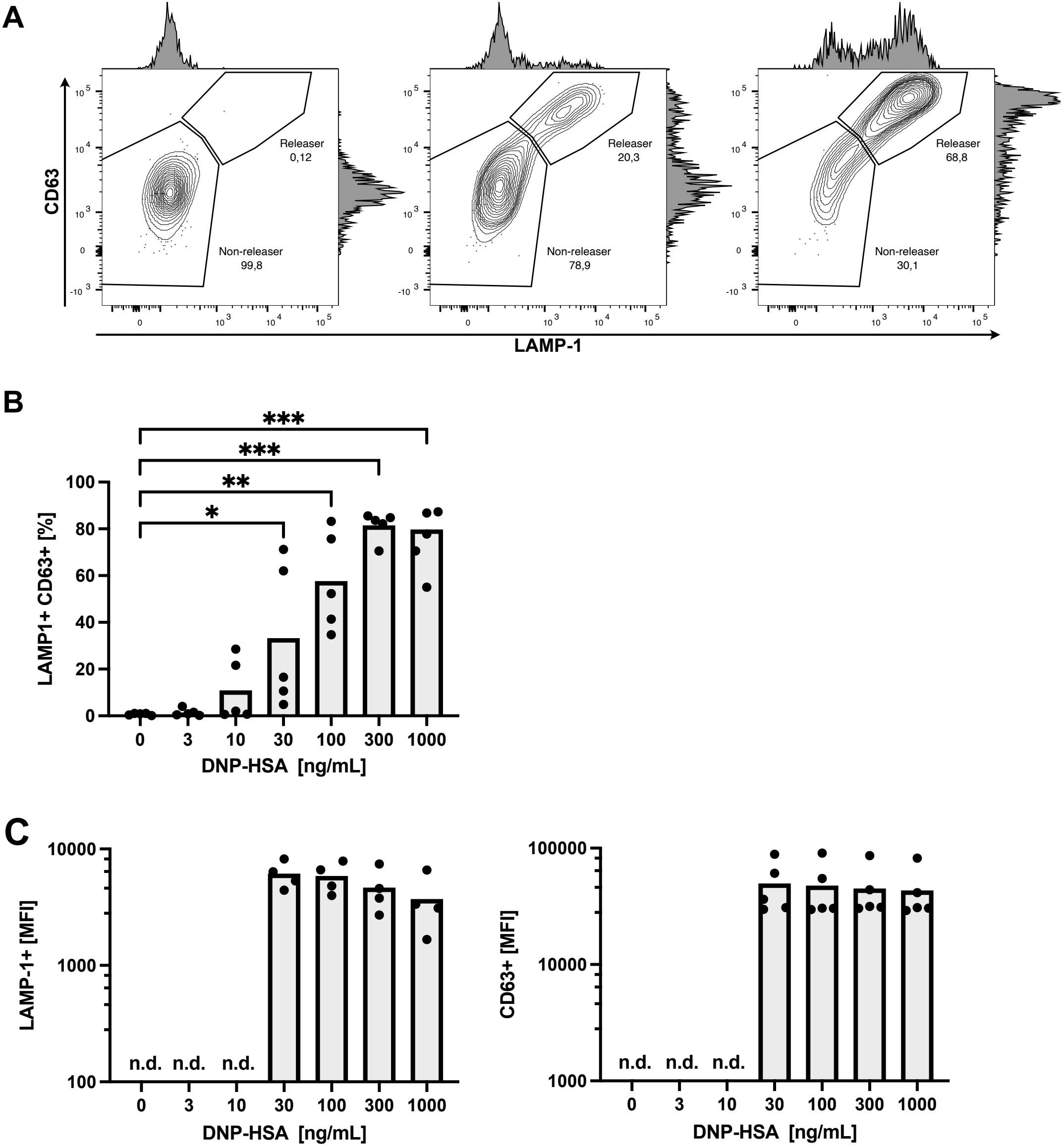
Mature peritoneal mast cells (PMCs) display an all-or-nothing degranulation pattern and distinct morphological changes upon activation. **(A–B)** *Ex vivo* peritoneal mast cells (exPMCs) were isolated from mouse peritoneal lavage and incubated overnight in BMMC culture medium with antigen-specific IgE (clone SPE-7, anti-DNP-HSA). Following stimulation with the indicated concentrations of DNP-HSA, cells were stained with antibodies against FcεRI and KIT and further analyzed by flow cytometry. **(A)** Representative contour plots of CD63 vs. LAMP-1 surface expression. **(B)** Summary bar graphs showing the percentage of LAMP-1^+^ CD63^+^ releasers at each antigen dose. **(C)** MFI of LAMP-1^+^ and CD63^+^ gated populations as a population-level summary (independent of antigen dose). MFI values of unstimulated cells were set to zero (n.d.). Statistical analysis: Two-way ANOVA with multiple comparisons (post hoc test). Only statistically significant comparisons are indicated.

These results demonstrate that fully mature, peritoneal MCs corroborate our initial findings that MC degranulation follows an all-or-nothing pattern.

### The all-or-nothing response pattern also applies to primary human MCs

Mouse models do not always recapitulate human mast cell biology, a limitation that has been encountered in numerous studies and trials. Therefore, any regulation mechanism that is observable in murine cells must be validated in a human system. To this end, human peripheral blood–derived MCs (huPB-MCs) were generated from circulating CD34^+^ precursor cells. Activation of IgE-loaded FcεRI by anti-IgE antibody results in a distinct bifurcation of the cell population into LAMP-1^+^ CD63^+^ releasers and double-negative non-releasers (Figure 5A). Consistent with the observations in murine MCs, the number of releasers increases in a dose-dependent manner in huPB-MCs, while there are no significant changes in the degree of degranulation per cell in relation to the stimulation strength (Figure 5B+C).

**Figure 5:**
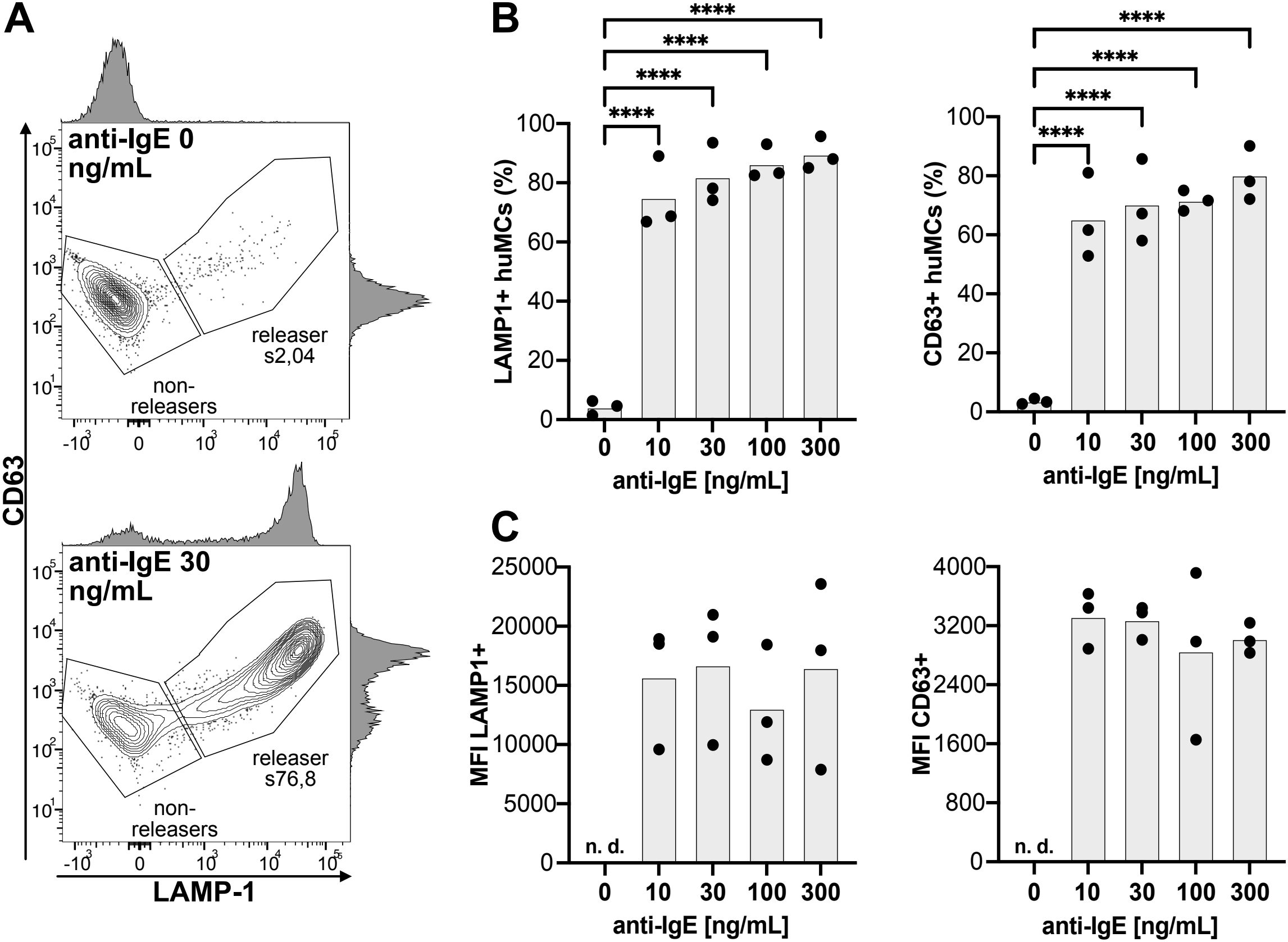
Primary human mast cells exhibit an all-or-nothing degranulation response. **(A–C)** Human peripheral blood–derived mast cells (huPB-MCs) were differentiated from CD34^+^ precursor cells over 45 days. Cells were stimulated with the indicated concentrations of anti-IgE antibody and subsequently stained for surface LAMP-1 and CD63. **(A)** Representative contour plots showing bifurcation into LAMP-1^+^ CD63^+^ releasers and double-negative non-releasers. **(B)** Percentage of LAMP-1^+^ CD63^+^ cells across the stimulation range. **(C)** Mean fluorescence intensity (MFI) of gated LAMP-1^+^ and CD63^+^ populations. MFI values were normalized to the unstimulated condition (n.d.). Cell identity and purity after differentiation (CD45^+^ FcεRI^+^ KIT^+^) are shown in Figure S6. Statistical analysis: Two-way ANOVA with multiple comparisons (post hoc test). Only statistically significant comparisons are indicated.

These results bolster the significance of our observations by showing that primary human MCs degranulate in an all-or-nothing process and that this regulation of human MCs can be faithfully modeled using murine BMMCs and exPMCs.

## Discussion

Mast cell responses are commonly described as graded population-level outputs that scale with antigen dose. However, single-cell analyses reveal that degranulation is fundamentally binary: individual mast cells either undergo full exocytosis or remain non-releasing. Although this behavior is visible in certain primary datasets, it is often obscured when results are summarized as population averages.

Here, we demonstrate that this binary behavior is not stochastic noise nor a transient consequence of stimulation conditions. By tracking individual mast cells across sequential FcεRI stimulations, we show that degranulation propensity is biased at the level of the single cell. Cells that degranulate once are disproportionately likely to do so again, a pattern incompatible with independent activation decisions. These findings establish a cell-intrinsic activation bias that governs whether an individual mast cell crosses the digital degranulation threshold at a given antigen concentration. This bias is probabilistic rather than deterministic. Prior degranulation increases the likelihood of subsequent degranulation but neither implies nor requires stable cell fate commitment. This parallels probabilistic activation models described in T cells, where heterogeneous but structured differences between individual cells regulate the likelihood of digital commitment without irreversible fate decisions (21, 22). Cell-to-cell variability as a result of structured, non-genetic heterogeneity, would allow different response propensities to persist in individual cells over defined timescales. Thus, a graded population response reflects the sum of binary single-cell activation decisions governed by a continuum of intrinsic activation bias across the population, rather than graded secretion intensities of each cell.

Historically, MC degranulation has been interpreted as a graded process based on bulk assays (4, 5). Notably, flow cytometry–based studies, including MAT applications, already quantify the frequency of CD63^+^ cells, yet describe this readout in terms that imply graded per-cell responses (11–13). Our data, together with those of Joulia et al. (10), indicate that such values report the frequency of cells crossing a degranulation threshold, not the extent of degranulation per cell.

Our findings indicate that the canonical dose–response pattern arises not from variable degrees of degranulation within individual cells but from differences in the fraction of cells that cross a defined activation threshold. Thus, graded population behavior can be reconciled with binary single-cell decisions governed by intrinsic activation bias. Critically, any interpretation of a bifurcation into releasing and non-releasing subpopulations requires that non-releasing cells be functionally competent and be equally stimulated but fail to cross a degranulation threshold. Building on isolated, earlier observations in rat peritoneal mast cells and human mast cells (7, 10), our data integrate these findings and clarify how graded population responses emerge from digital single-cell events.

Analyses in other cellular systems indicate that heterogeneity in clonal cell populations can arise from non-genetic variability in protein abundance and signaling state and may gradually re-equilibrate through protein turnover and cell division (23). This concept does not require fixed lineage identities and may explain releaser and non-releaser distributions and how they could converge over time.

Although we cannot formally exclude that degranulation itself induces downstream adaptations, the recurrence of the releaser phenotype is unlikely due to a “training” effect imposed by the initial stimulation at the receptor level. Releasers and non-releasers internalized surface IgE to a similar extent (Figure S3B). If anything, the slight trend toward lower residual IgE in releasers would reduce rather than enhance their responsiveness upon restimulation. In line with this, FcεRI-dependent activation of the MAPK/ERK pathway (24, 25, Zorn et al., 2018 #60536) was comparable between populations, confirming uniform receptor engagement. In contrast, releasers exhibited consistently higher intracellular Ca^2+^ amplitudes, while mobilization kinetics remained similar. Differences in ER size and thapsigargin responses (26) further support intrinsic variation in Ca^2+^ handling capacity. These findings are compatible with a model in which quantitative differences in Ca^2+^ amplitude bias the probability of crossing the degranulation threshold without altering the digital nature of the response itself. In contrast to Joulia et al. (10), we found elevated Ca^2+^ mobilization in releasers compared to non-releasers. This discrepancy likely reflects that retrospective identification of releasers by sequential stimulation resolves amplitude differences between the two populations that are otherwise masked.

Enhanced Ca^2+^ signaling in releasers was accompanied by augmented TNF expression. A consistent trend toward increased NFATc1 nuclear presence was observed in releasers (Figure S4D), but this difference did not reach statistical significance. The graded TNF production observed in non-releasers likely reflects NF-κB–dominated signaling, and it is conceivable that synergistic NFAT and NF-κB activation contributes to transcriptional amplification in releasers (16). Given that NFAT functions as a digital integrator of Ca^2+^ signals (27), it could represent a mechanism that translates graded upstream differences into binary effector decisions. The observed heterogeneity of nuclear NFAT levels in resting cells might be the consequence of variations in the equilibrium of basal nuclear export and import (28, 29). Differences in ER volume and Ca^2+^ store capacity could in principle bias this equilibrium toward greater basal nuclear NFAT accumulation, thereby lowering the digital activation threshold. In this vein, constitutive nuclear NFAT with functional consequences in resting immune cells has been reported in regulatory T cells (30).

Since non-releasers are TNF competent, degranulation and cytokine production reveal distinct modes of signal interpretation. While degranulation represents a solely threshold-limited decision, TNF production is the amalgamation of a graded NF-κB-driven response at subthreshold stimulation and the synergistic contribution of threshold-limited NFAT activation. Similar separations between digital and analog outputs have been described in T cells and NK cells (31, 32, Reefman et al., 2010 #289173), supporting the broader principle that binary commitment and graded transcriptional modulation can coexist within the same signaling network.

The intrinsic activation bias has potential implications for clinical heterogeneity in allergic and other mast cell–associated diseases since it is evident in primary human mast cells. If mast cell populations in certain individuals are characterized by quantitatively altered intrinsic activation bias, a larger fraction of cells may commit to degranulation at a given antigen concentration, thereby amplifying clinically relevant symptoms. Functional assays such as the MAT (11), which quantifies the frequency of CD63^+^ cells, capture the propensity of mast cells to engage the degranulation program largely independent of the amount of mediator released per responding cell. As such, the MAT may provide a functional measure of patient-specific differences in intrinsic activation bias, reflecting the underlying response potential of the mast cell population.

Several limitations should be acknowledged. Our analyses were performed under defined *in vitro* stimulation conditions. In vivo, mast cells operate within complex tissue environments where additional regulatory inputs may modulate the manifestation of intrinsic activation bias. Moreover, most experiments were conducted in mast cells derived from healthy donors and laboratory models; the distribution and stability of intrinsic activation bias in disease contexts require further investigation. Finally, the CD63 and LAMP-1 surface exposure report commitment to granule exocytosis rather than direct mediator quantification, and integration with mediator measurements may further refine functional interpretation.

Future work should define the molecular determinants that give rise to intrinsic activation bias. Whether this bias reflects differences in Ca^2+^ handling, signal integration thresholds, transcriptional circuitry, metabolic state, or epigenetic configuration remains to be determined. High-resolution single-cell profiling approaches may uncover stable signatures associated with biased activation states.

Ultimately, our findings support a conceptual reframing of mast cell biology: rather than viewing mast cells in culture or within the same tissue as a homogeneous population responding uniformly to stimulus strength, they should be understood as a continuum of cells characterized by intrinsic activation bias, which governs their propensity for engaging high-threshold effector programs.

## Author Contributions

Conceptualization: MK, MH. Methodology: MK, AÖ-K, AH. Investigation: AÖ-K, AH, CK, TvN, JB, TK, MK. Formal analysis: AÖ-K, AH, CK, TvN, JB, TK, MK. Funding acquisition: MK. Writing, original draft: MK. Writing – review & editing: MH. All authors approved the submitted version.

## Acknowledgement

We thank Tanja Nöcker for excellent technical support.

## Use of generative AI

The authors used generative AI (Claude Opus 5.5, Anthropic) to assist in formulating text and for language editing. Study design, experiments, data analyses, and interpretation were carried out by the authors without the use of generative AI. The null-model analysis of sequential degranulation (see Methods) was developed with the assistance of ChatGPT 5.1 (OpenAI); the authors verified the model, its assumptions, and all resulting calculations. The authors reviewed and edited all generated content and take full responsibility for the content of the publication.

## Ethics Statement

The procurement of primary murine cells followed German animal welfare regulations and the Principles of Laboratory Animal Care. Animals were maintained at the Institute of Laboratory Animal Science, Medical Faculty of RWTH Aachen University, which is licensed by the Veterinary Office of the Städteregion Aachen for laboratory animal husbandry and breeding and operates under a certified quality management system DIN ISO 9001/2015. All procedures involving mice were evaluated by the animal welfare officer and authorized by the Landesamt für Natur, Umwelt und Verbraucherschutz NRW (LANUV), Recklinghausen (AZ 84-02.04.2016.A496) Human CD34 precursor cells were obtained from leukocyte reduction chambers of anonymous blood donors provided by the Department of Transfusion Medicine, University Hospital RWTH Aachen. Their use for research purposes was approved by the Ethics Committee of the Medical Faculty of RWTH Aachen University [EK 473-21].

## Data Availability Statement

The data that support the findings of this study are available from the corresponding author upon reasonable request.

## Materials & Methods

### Cell sources

#### Bone marrow–derived mast cells (BMMCs)

BMMCs were generated from 6–8 week old 129sv x C57BL/6 mice. Femurs were flushed with BMMC medium [RPMI-1640 supplemented with 10% heat-inactivated FCS (PAN Biotech), 1% penicillin/streptomycin (Sigma-Aldrich), 10 mM HEPES pH 7.5 (Sigma-Aldrich), 50 µM β-mercaptoethanol (Sigma-Aldrich), and recombinant murine IL-3 supplied as conditioned medium from the X63Ag8-653 myeloma cell line (33)]. Cultures were maintained at 37 °C, 5% CO2 and replenished every 2–3 days. Differentiation was confirmed by flow cytometry for FcεRIα (clone MAR-1, BioLegend) and KIT (CD117, clone 2B8, BioLegend); cultures with >95% FcεRIα^+^ KIT^+^ cells were used for experiments.

#### Ex vivo peritoneal mast cells (exPMCs)

exPMCs were isolated from C57BL/6 mice by peritoneal lavage with PBS immediately after sacrifice. Cells were washed, resuspended in complete BMMC medium containing 0.3 µg/mL anti-DNP IgE (SPE-7, Sigma-Aldrich, Cat. D8406), and sensitized overnight at 37 °C. The following day, exPMCs were washed, resuspended in stimulation medium, and distributed into 96-well plates for functional assays. exPMCs were defined as SSC^med-hi^, FcεRIα^+^, KIT^+^, and lineage-negative, using a FITC-conjugated antibody cocktail against Ly6G/Ly6C (RB6-8C5, BioLegend, Cat. 108406), CD45R/B220 (RA3-6B2, Cat. 103206), CD11b (M1/70, Cat. 101206), CD3ε (145-2C11, Cat. 100306) and TER-119 (TER-119, Cat. 116206). Positive gating was performed with anti-CD117 (KIT; BioLegend) and anti-FcεRIα (MAR-1, BioLegend; FITC or APC).

#### Human peripheral blood–derived mast cells (huPB-MCs)

huPB-MCs were differentiated from CD34^+^ precursor cells obtained from leukocyte reduction chambers (Department of Transfusion Medicine, University Clinic RWTH Aachen). CD34^+^ cells were isolated by Ficoll-Paque™ density gradient centrifugation followed by magnetic enrichment (EasySep™ Human CD34 Positive Selection Kit II, Stemcell Technologies). huPB-MCs were differentiated as described (34). In brief, cells were cultured in StemPro-34 medium supplemented with 100 ng/mL recombinant human IL-6 (BioLegend, Cat. 570802), 100 ng/mL SCF (BioLegend, Cat. 579702), and, during the first week, 30 ng/mL IL-3 (BioLegend, Cat. 578002). Prior to stimulation experiments, 10 ng/mL IL-4 (BioLegend, Cat. 574002) was added to promote FcεRI surface expression. Differentiation was confirmed by morphology and flow cytometry for FcεRIα and KIT; cultures with >90% FcεRIα^+^ KIT^+^ cells at 5–8 weeks were used for experiments.

#### Sequential antigen stimulation of mast cells

Sequential stimulation was performed to retrospectively identify releaser and non-releaser mast cell populations. On day 1, cells were counted, adjusted to 3 × 10^6^ cells/mL in complete medium, and sensitized with 0.3 µg/mL anti-DNP IgE (SPE-7, Sigma-Aldrich). After overnight incubation at 37 °C, cells were washed twice with PBS (1200 rpm, 5 min, 4 °C), resuspended in stimulation medium, and equilibrated for ≥15 min at 37 °C. On day 2, cells (2 × 10^5^ in 200 µL) were stimulated with DNP-HSA (Sigma-Aldrich) for 20 min in the presence of fluorochrome-conjugated anti-LAMP-1 (clone 1D4B, BioLegend). The antibody was included during stimulation to ensure stable labeling of degranulating cells, even after LAMP-1 internalization. Stimulation was stopped by centrifugation (1000 rpm, 5 min, 4 °C), and cells were resuspended in fresh complete medium and cultured for 3 days. On day 4, cells were resensitized with 0.15 µg/mL anti-DNP IgE and incubated overnight. On day 5, cells were washed, resuspended in stimulation medium, equilibrated for ≥15 min at 37 °C, and subjected to a second (terminal) stimulation with DNP-HSA for 20 min. Following stimulation, cells were centrifuged (1000 rpm, 5 min, 4 °C), resuspended in FACS buffer [PBS, 3% FCS, 6.5% NaNO_4_], and stained with anti-LAMP-1 (clone 1D4B, BioLegend) conjugated to a different fluorochrome before acquisition on a BD FACSCanto II (BD Biosciences).

### Degranulation assays

Degranulation was assessed in bone marrow–derived mast cells (BMMCs), *ex vivo* peritoneal mast cells (exPMCs), and human peripheral blood–derived mast cells (huPB-MCs) by β-hexosaminidase release and by surface expression of LAMP-1/CD63. For the enzymatic assay, cells were resuspended in stimulation medium (RPMI without phenol red, supplemented with 0.1% BSA) and seeded at 1.3 × 10^6^ cells/mL in 96-well plates. After 20 min equilibration at 37 °C, cells were pretreated with EDTA (Sigma-Aldrich, Cat. E6758) where indicated and stimulated with DNP-HSA (Sigma-Aldrich) for 20 min. Supernatants and cell pellets were collected; pellets were lysed in stimulation medium containing 0.5% NP-40. β-Hexosaminidase activity was quantified using p-nitrophenyl-N-acetyl-β-D-glucosaminide (Sigma-Aldrich) as substrate. Absorbance was measured at 405 nm, and percent degranulation was calculated as supernatant / (supernatant + lysate) × 100. For flow cytometric detection, cells were sensitized with IgE overnight: BMMCs and exPMCs with anti-DNP IgE (clone SPE-7, Sigma-Aldrich) and huPB-MCs with human myeloma IgE (Sigma-Aldrich, Cat. 401152). After 20 min equilibration in stimulation medium, cells (2 × 10^5^/well) were stimulated with titrated concentrations of DNP-HSA for 20 min. Stimulation was stopped on ice, cells were washed and stained with fluorochrome-conjugated anti-LAMP-1 (clone 1D4B, BioLegend) and, where indicated, anti-CD63 (clone NVG-2, BioLegend) for 45 min. Samples were acquired on a BD FACSCanto II (BD Biosciences) and analyzed with FlowJo v10.

### Intracellular cytokine staining

Intracellular TNF production was assessed in BMMCs and exPMCs. Cells were sensitized with anti-DNP IgE (SPE-7, Sigma-Aldrich) overnight and resuspended in stimulation medium. To ensure stable labeling of degranulating cells despite rapid reinternalization of LAMP-1, fluorochrome-conjugated anti-LAMP-1 (clone 1D4B, BioLegend) was included in the culture medium at the start of stimulation. Cells were then stimulated with titrated concentrations of DNP-HSA (Sigma-Aldrich) for 4 h at 37 °C. Following stimulation, cells were washed, fixed in 4% paraformaldehyde (Serva), permeabilized (BioLegend Intracellular Staining Permeabilization Wash Buffer), and stained with anti-TNF-α (clone MP6-XT22, BioLegend, Cat. 506305) for 45 min. Samples were acquired on a BD FACSCanto II (BD Biosciences) and analyzed using FlowJo v10.

### Kinetic measurement of intracellular Ca^2+^ mobilization by flow cytometry

BMMCs were prepared by sequential stimulation to distinguish releaser and non-releaser populations, as described above. On the day of measurement, cells were loaded with Fluo-4 AM (Lumiprobe, Cat. 21080) in stimulation medium containing 1 mM EDTA (Sigma-Aldrich) for 45 min at room temperature, washed, equilibrated at 37 °C, and analyzed on a BD FACSCanto II (BD Biosciences). To maintain physiological conditions during acquisition, FACS tubes were kept at 37 °C using a custom heating device. Stimulation with DNP-HSA (Sigma-Aldrich) or calcium-modulating agents [thapsigargin (Abcam, Cat. ab120286) or A23187 (Sigma-Aldrich, Cat. C7522)] was performed by direct injection through a modified tube system, allowing homogeneous mixing without interrupting the measurement. After a 30 s baseline, fluorescence was continuously recorded for 300–330 s. Data were analyzed with FlowJo v10 (BD Biosciences). Releasers (CD63^+^/LAMP-1^+^) and non-releasers (CD63^−^/LAMP-1^−^) were discriminated based on antibody labeling during the initial stimulation. Intracellular Ca^2+^ mobilization was quantified as mean fluorescence intensity over time and by calculating the area under the curve (AUC).

### Endoplasmic reticulum (ER) analysis

To assess ER size in releaser and non-releaser mast cells, bone marrow–derived mast cells (BMMCs) were stained with LumiTracker™ ER Green (Lumiprobe, Cat. 3711). Cells were centrifuged at 300 × g for 5 min at 4 °C, washed twice with pre-warmed Hank’s Balanced Salt Solution containing calcium and magnesium (HBSS; Gibco, Cat. 14025092) and resuspended at 1 × 10^6^ cells/mL in HBSS supplemented with 600 nM LumiTracker ER Green. After 30 min incubation at 37 °C, staining was terminated by centrifugation at 300 × g for 5 min at room temperature. Cells were washed twice with PBS and resuspended in FACS buffer (PBS, 2% FCS, 2 mM EDTA) for flow cytometric analysis.

### Null-model analysis of intrinsic degranulation bias

To distinguish a persistent cell-intrinsic degranulation bias from a random, stochastic decision, mast cells were classified after two sequential stimulations into four mutually exclusive categories based on their degranulation history (D1) and degranulation state (D2): double-negative (DN), D1-only, D2-only, and double-positive (DP, releasers at both time points). For each replicate, marginal response probabilities were calculated as p_1_ = (DP + D1-only)/100 and p_2_ = (DP + D2-only)/100. Under the null hypothesis of independence between the two stimulation events, the expected double-positive fraction was DP_exp_ = p_1_ × p_2_ × 100. The deviation from this null expectation (ΔDouble = DP_obs_ − DP_exp_) was calculated per replicate and tested against the null-model expectation of zero using a two-tailed Wilcoxon signed-rank test (exact). As a complementary effect-size measure, an Enrichment Index (EI) was calculated as the ratio of conditional re-degranulation probabilities, EI = P(D2^+^|D1^+^) / P(D2^+^|D1^−^) = [DP/(DP+D1-only)] / [D2-only/(DN+D2-only)], where EI = 1 indicates independence and EI > 1 indicates non-random enrichment of repeatedly degranulating cells among D1 responders.

## Statistical analyses

All statistical analyses were performed using GraphPad Prism (v11.0.2 for Mac, GraphPad Software, Boston, MA, USA) and SciPy version 1.18.0 (35).

