## Supplemental Data for "Mast cell degranulation is an all-or-nothing decision shaped by an intrinsic activation bias"

### Figure S1

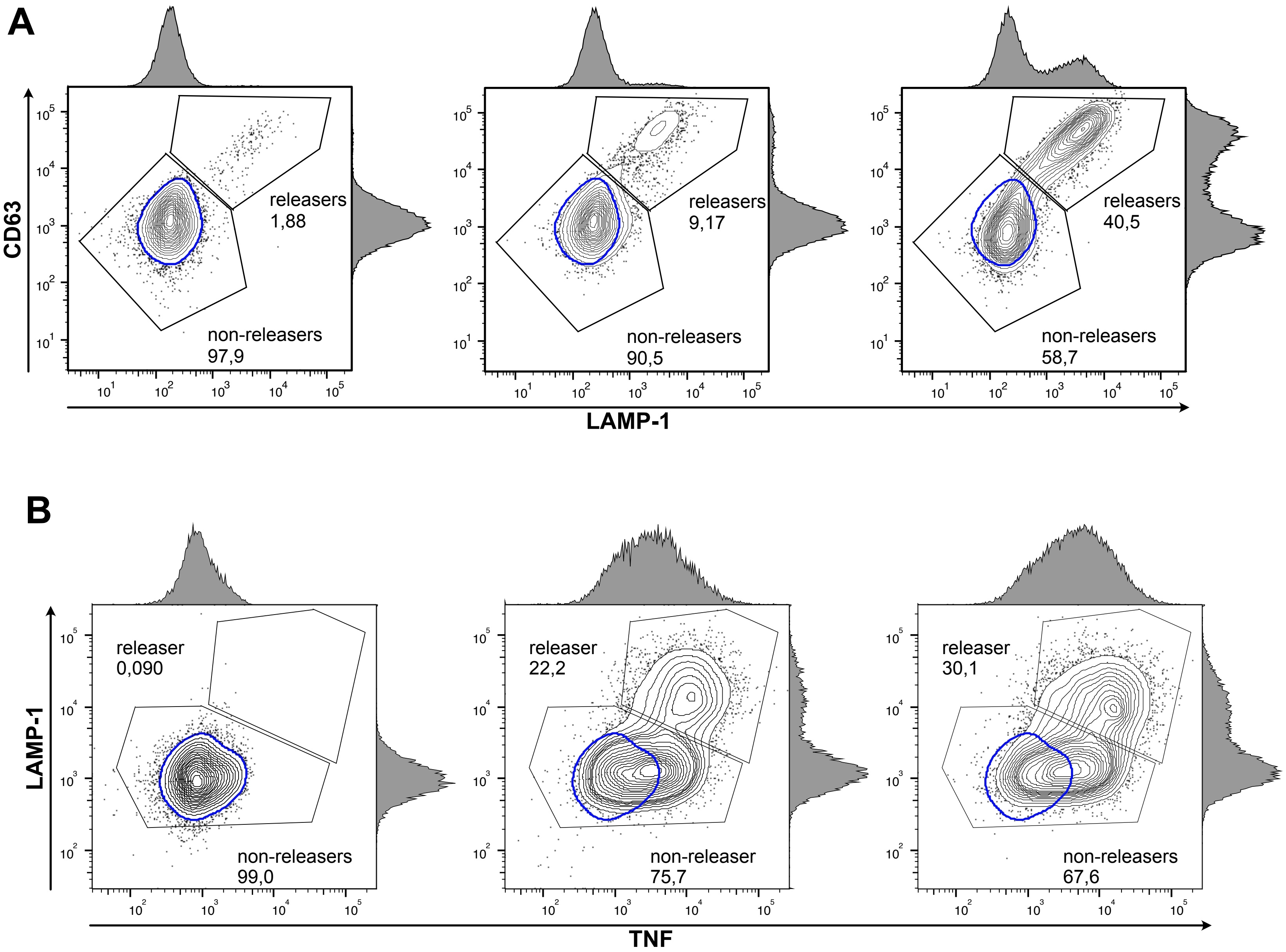


A
CD63
$10^5$ $10^4$ $10^3$ $10^2$ $10^1$
releasers 1,88
non-releasers 97,9
$10^1$ $10^2$ $10^3$ $10^4$ $10^5$
$10^5$ $10^4$ $10^3$ $10^2$ $10^1$
releasers 9,17
non-releasers 90,5
$10^1$ $10^2$ $10^3$ $10^4$ $10^5$
$10^5$ $10^4$ $10^3$ $10^2$ $10^1$
releasers 40,5
non-releasers 58,7
$10^1$ $10^2$ $10^3$ $10^4$ $10^5$
LAMP-1
B
LAMP-1
$10^5$ $10^4$ $10^3$ $10^2$
releaser 0,090
non-releasers 99,0
$10^2$ $10^3$ $10^4$ $10^5$
$10^5$ $10^4$ $10^3$ $10^2$
releaser 22,2
non-releaser 75,7
$10^2$ $10^3$ $10^4$ $10^5$
$10^5$ $10^4$ $10^3$ $10^2$
releaser 30,1
non-releasers 67,6
$10^2$ $10^3$ $10^4$ $10^5$
TNF

**Figure S1: Single-cell contour plots reveal bifurcation into releasers and non-releasers and confirm functional activity of non-degranulating mast cells.**

**(A)** WT BMMCs were sensitized overnight with antigen-specific IgE (clone SPE-7, anti-DNP-HSA) and stimulated with 0 (left), 3 ng/mL (middle), or 30 ng/mL (right) DNP-HSA for 20 min. Cells were stained for surface LAMP-1 and CD63. Contour plots show LAMP-1 (x-axis) vs. CD63 (y-axis). The outer contour of the unstimulated population is highlighted in blue and overlaid on all plots to indicate the origin of both releasers (double-positive) and non-releasers (double-negative). Adjunct histograms show marginal distributions along each axis.

**(B)** BMMCs were stimulated with the indicated antigen concentrations in the presence of anti-LAMP-1 antibody and Brefeldin A. After 4 h, intracellular TNF staining was performed. Contour plots show TNF (x-axis) vs. LAMP-1 (y-axis). Blue overlays represent the unstimulated contour as in (A). Notably, even LAMP-1$^{-}$ non-releasers display a rightward shift on the TNF axis, indicating active cytokine production. Adjunct histograms show marginal distributions for both parameters. Panels show representative data corresponding to Figure 1.

### Figure S2

**A**

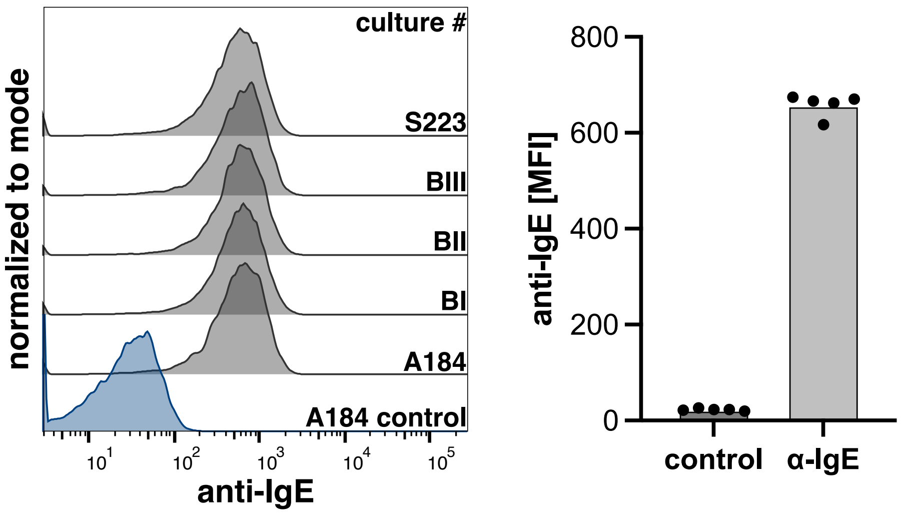


**B**

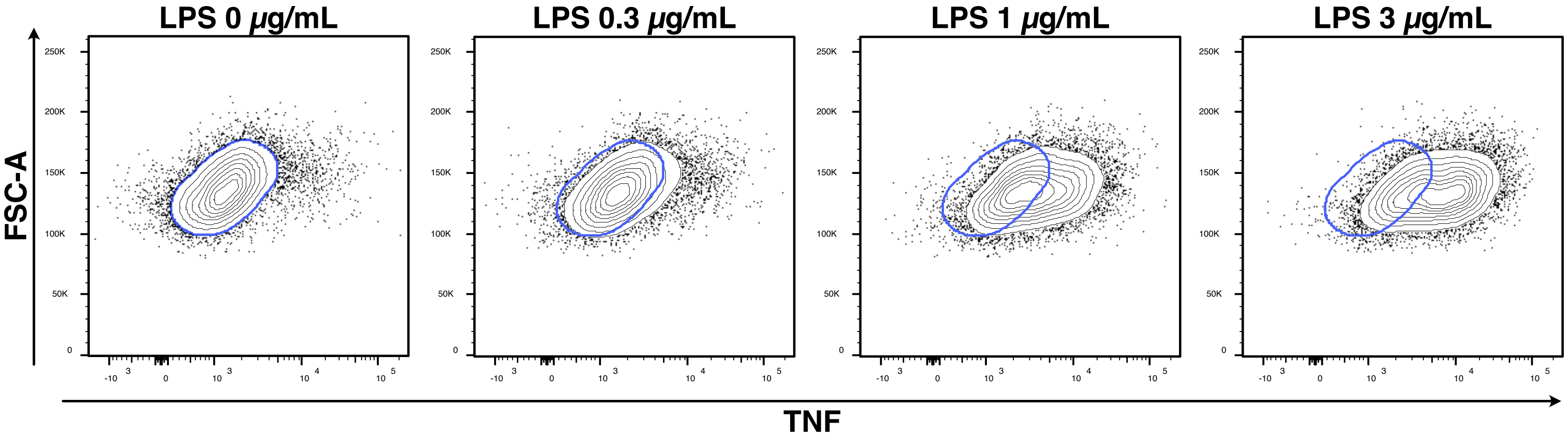


**C**

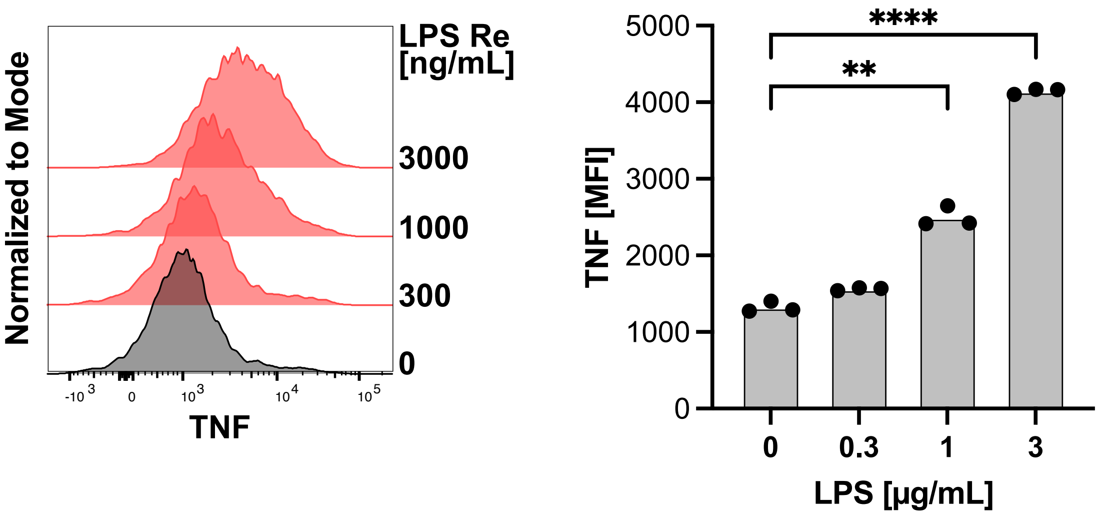


**D**

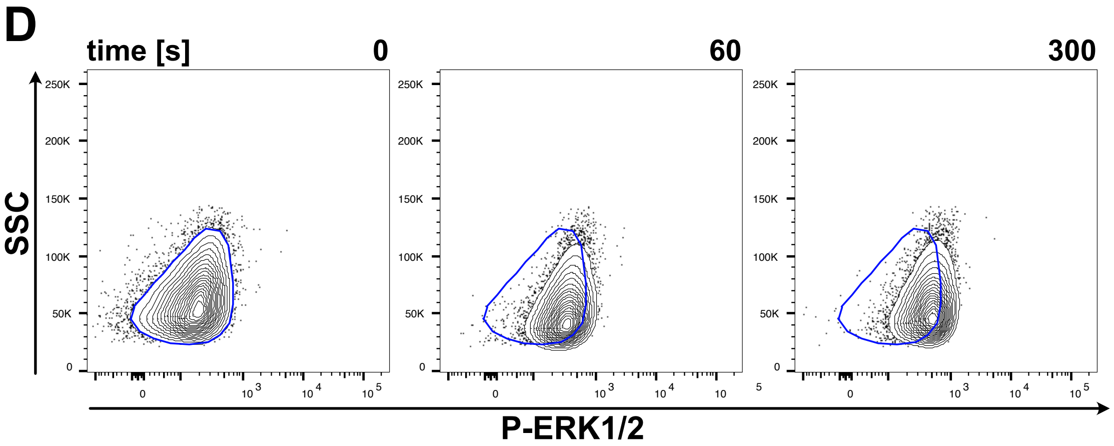


**E**

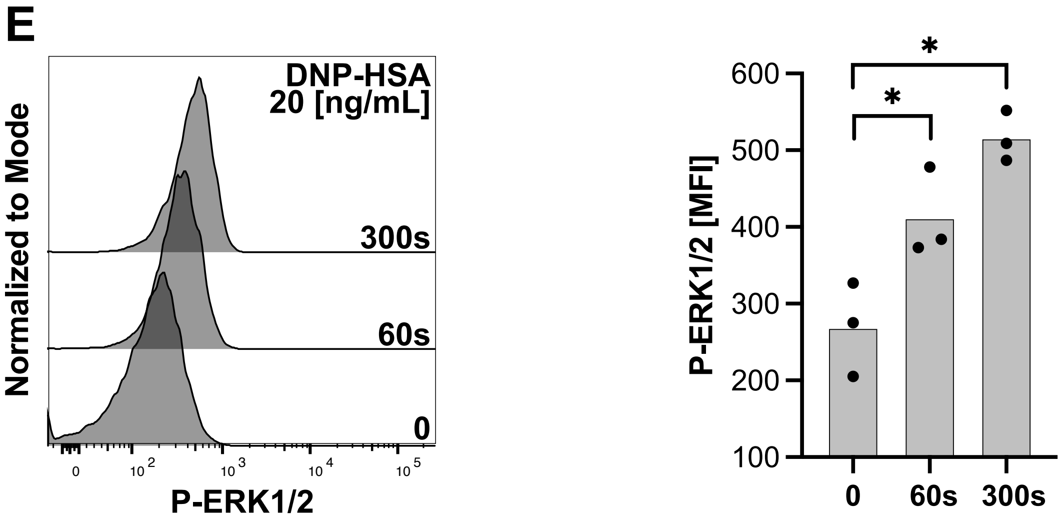

#### Figure S2: non-releasers are fully functional MCs

**(A)** WT BMMCs from five individual mice were sensitized overnight with antigen-specific IgE (clone SPE-7, anti-DNP-HSA) and stained with an anti-IgE antibody. Left: histogram overlay; right: summary bar graph.

**(B–C)** WT BMMCs were stimulated with the indicated concentrations of LPS-Re for 4 h, followed by intracellular TNF staining. **(B)** Contour plots of a representative experiment; **(C)** histogram overlay (left) and summary bar graph (right).

**(D–E)** WT BMMCs were sensitized with IgE and stimulated with 20 ng/mL DNP-HSA for either 60 or 300 s. **(D)** Contour plots of a representative experiment; **(E)** histogram overlay (left) and summary bar graph (right).

Statistical analysis: Two-way ANOVA with multiple comparisons (post hoc test). Only statistically significant comparisons are indicated.

### Figure S3

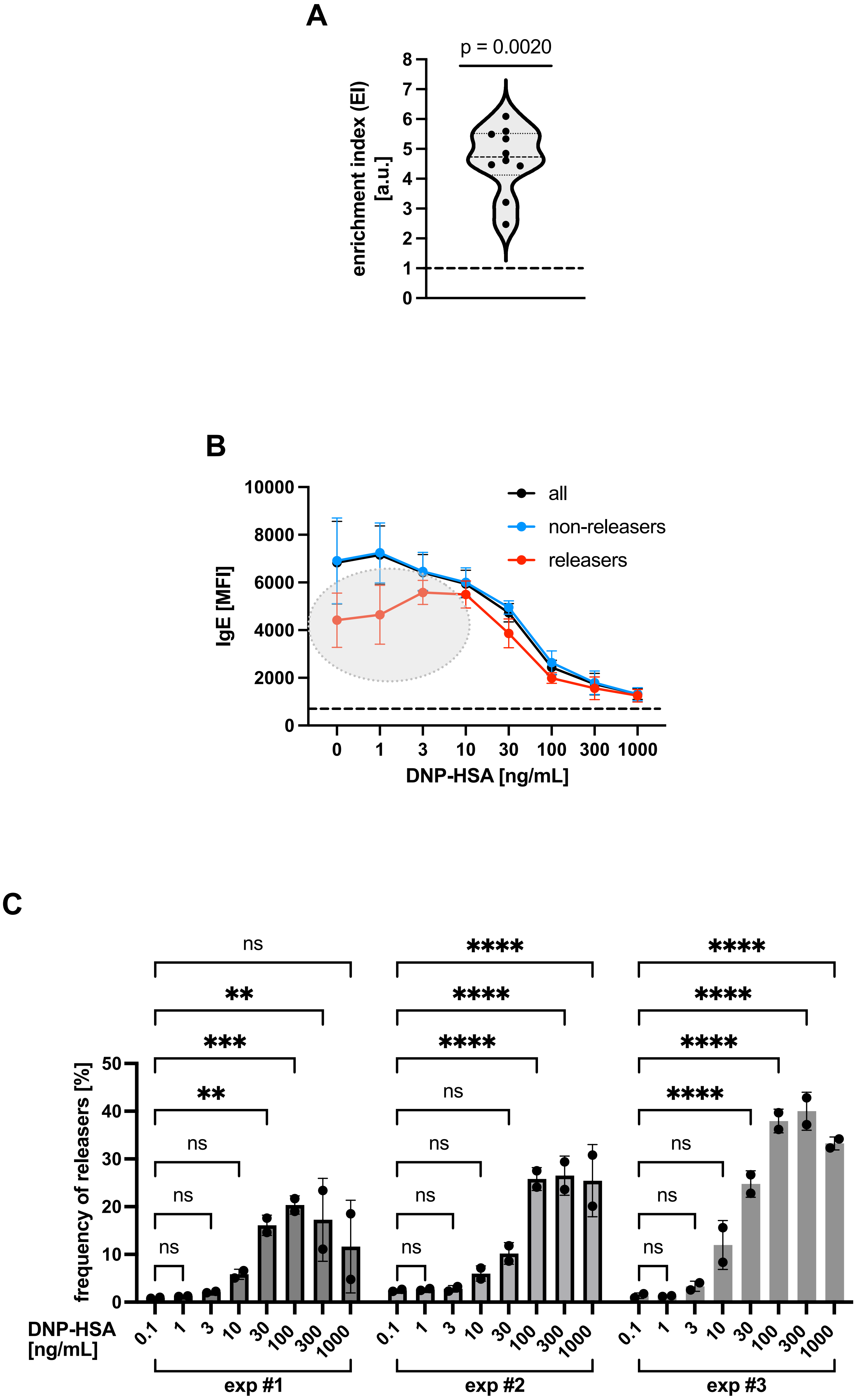


A
p = 0.0020
enrichment index (EI) [a.u.]
8
7
6
5
4
3
2
1
0

B
IgE [MFI]
10000
8000
6000
4000
2000
0
all
non-releasers
releasers
0 1 3 10 30 100 300 1000
DNP-HSA [ng/mL]

C
frequency of releasers [%]
50
40
30
20
10
0
ns
**
***
**
ns
ns
ns
****
****
****
ns
ns
ns
ns
****
****
****
****
ns
ns
ns
DNP-HSA [ng/mL]
0.1 1 3 10 30 100 300 1000
exp #1
0.1 1 3 10 30 100 300 1000
exp #2
0.1 1 3 10 30 100 300 1000
exp #3

#### Figure S3: Enrichment index of recurrence of the releaser phenotype

**(A)** The enrichment index (EI) quantifies whether mast cells that degranulate upon an initial FcεRI-mediated stimulation (“releasers”) are more likely to degranulate again upon restimulation than cells that did not degranulate during the first stimulation (“non-releasers”). To this end, the probability of degranulation at day 2 was compared between day-1 releasers and day-1 non-releasers.
The EI is defined as the ratio of these two conditional probabilities:

$$\text{EI} = \frac{P(\text{releaser at day 2} \mid \text{releaser at day 1})}{P(\text{releaser at day 2} \mid \text{non-releaser at day 1})}$$

An EI of 1 corresponds to a stochastic null model in which degranulation decisions at day 1 and day 2 are independent and solely determined by the overall fraction of degranulating cells at each stimulation. Under this model, prior releaser and non-releaser status does not influence the probability of degranulation upon restimulation. EI values greater than 1 indicate a preferential recurrence of the releaser phenotype upon sequential stimulation. Importantly, an elevated EI does not imply deterministic behavior or fixed cell identities but reflects a biased probability of repeated degranulation consistent with a cell-intrinsic activation bias. Each data point represents one independent experiment. Statistical significance was assessed by one-sample testing against the null expectation EI = 1 using a one-sample t-test and a Wilcoxon signed-rank test. Asterisks indicate statistical significance relative to the null model. **(B)** BMMCs were sensitized with IgE (SPE-7) overnight and stimulated with DNP-HSA as indicated in the presence of anti-LAMP-1 antibodies. After 20 min, the cells were washed and reseeded in complete medium. After 24 h, the cells were stained with anti-IgE antibodies and analyzed by FACS. Releasers could not be detected from 0 to 3 ng/mL DNP-HSA (grey area), and values were excluded. (n=3). **(C)** Frequency of $\text{LAMP-1}^{+}$ releasers. BMMCs were treated as in (B). Significant occurrence of releasers was tested by 2-way ANOVA with Sidak post-test.

### Figure S4

**A**

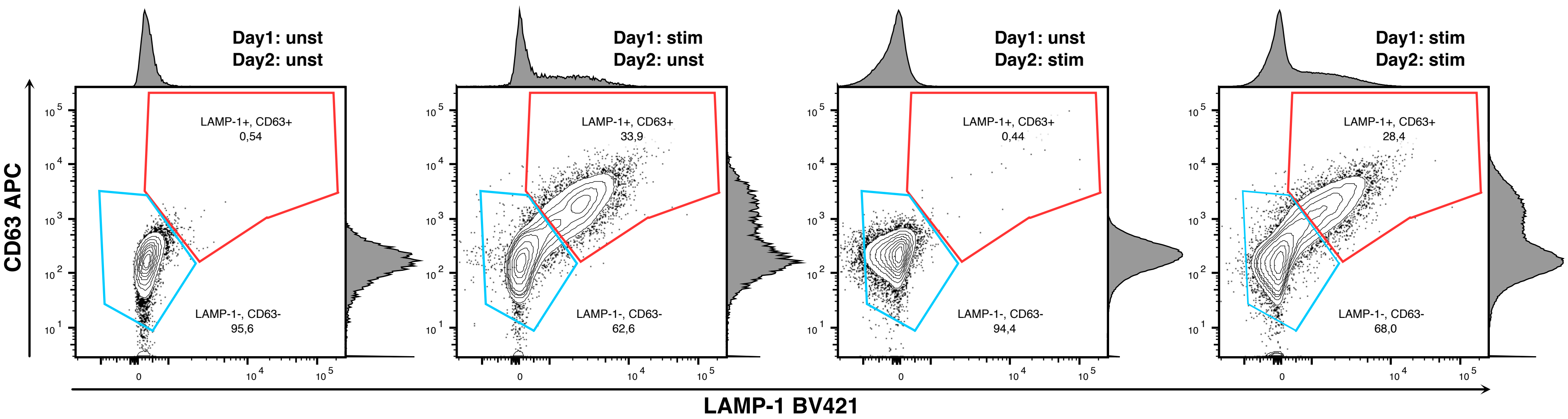


**B**

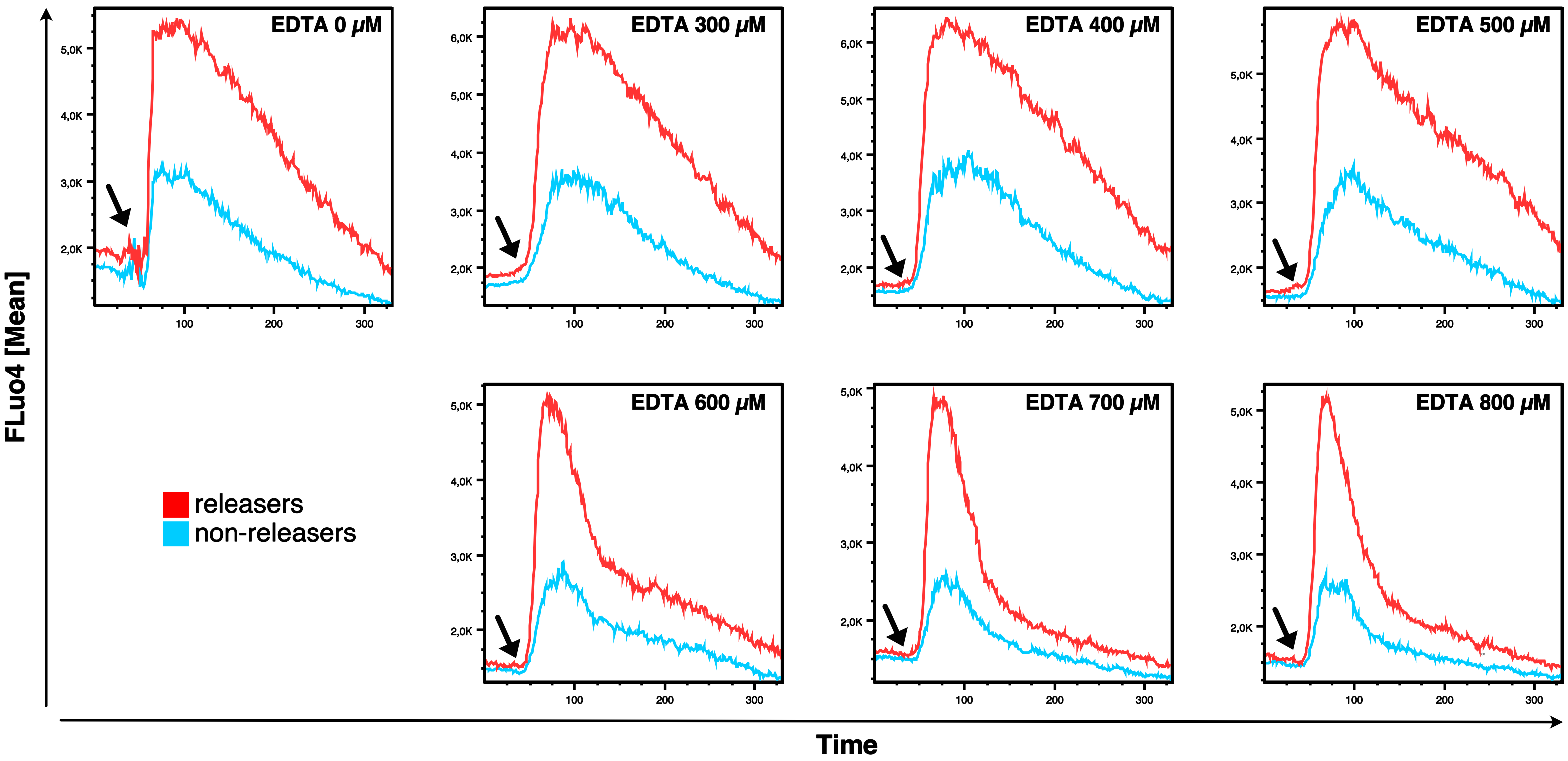


**C**

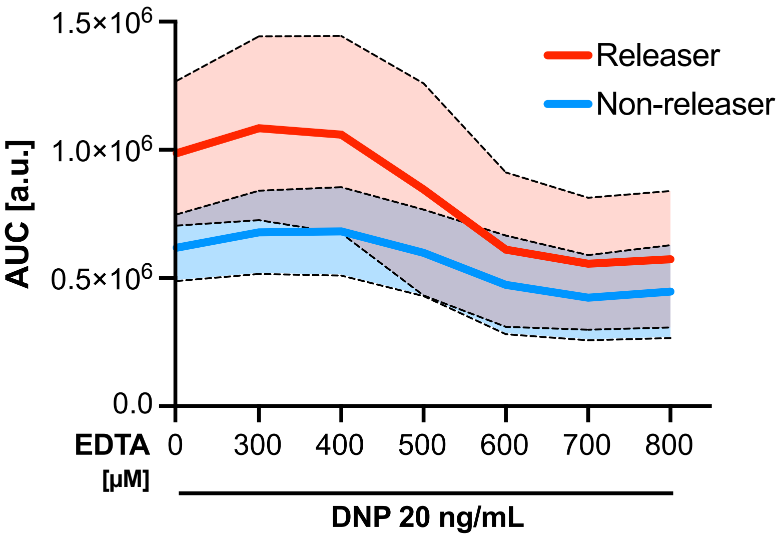


**D**

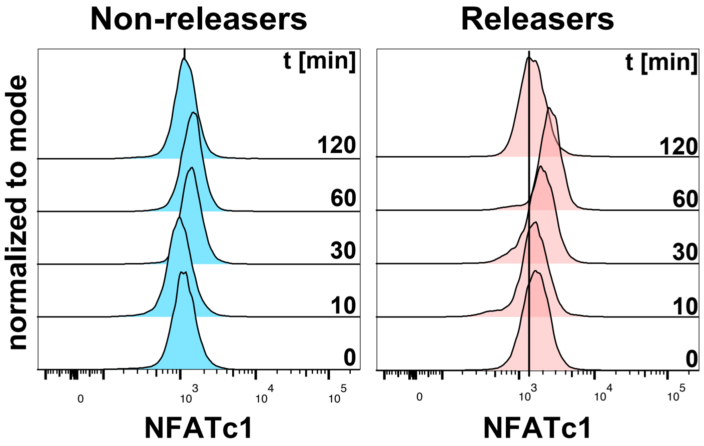


**E**

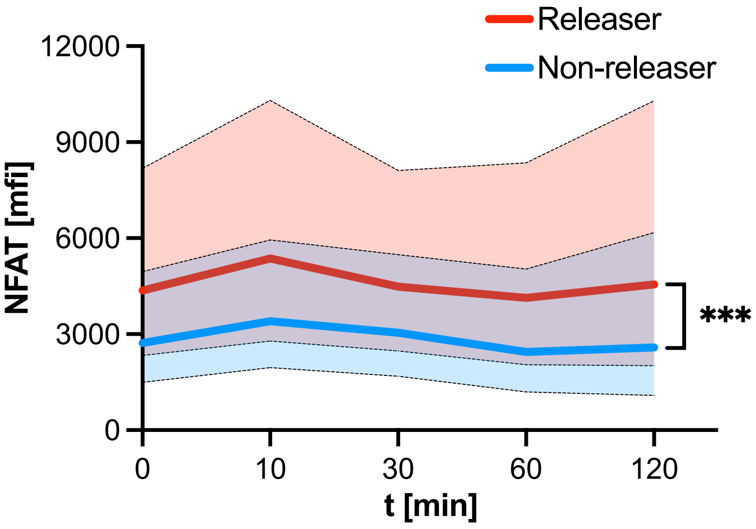


**F**

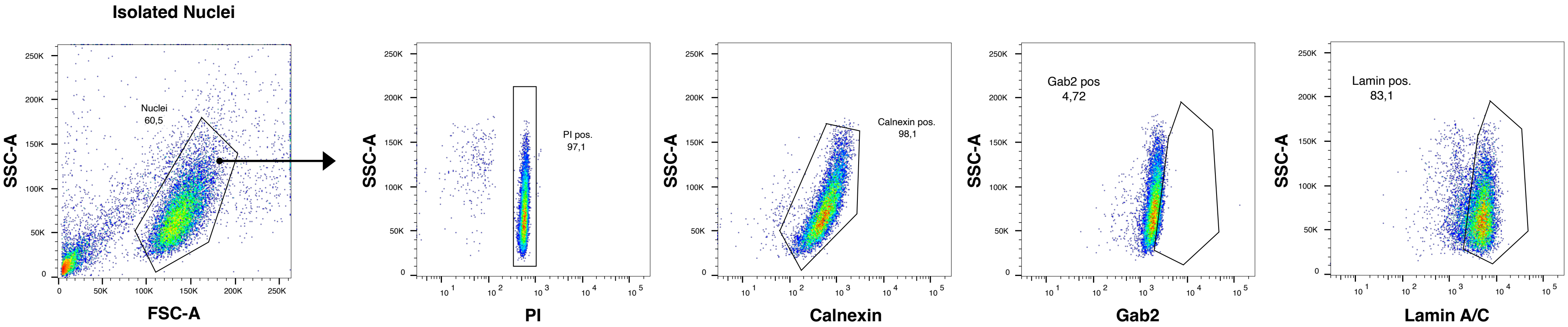

#### Figure S4: Identification of releaser and non-releaser BMMCs and their calcium response

**(A–C)** BMMCs were stimulated on day 1 with DNP-HSA (30 ng/mL, 20 min) and surface labeled with anti-LAMP-1 and anti-CD63 to discriminate releaser from non-releaser populations. On day 3, cells were restimulated with DNP-HSA (30 ng/mL), and $Ca^{2+}$ mobilization was recorded by live Fluo-4 fluorescence.

**(A)** Gating strategy of releaser and non-releaser BMMCs with respective controls.

**(B)** $Ca^{2+}$ kinetics in the presence of increasing concentrations of EDTA. The initial ER-derived peak is EDTA-independent and markedly enhanced in releaser cells.

**(C)** Summary graph showing the area under the curve (AUC) from the exemplar kinetics shown in (B).

**(D–F)** BMMCs were stimulated on day 1 with DNP-HSA (30 ng/mL, 20 min), surface labeled with anti-CD63, and magnetically sorted into releaser and non-releaser populations. On day 3, cells were restimulated with DNP-HSA (30 ng/mL) for the indicated time points, and nuclei were extracted and analyzed by FACS. **(D)** Exemplary histograms of isolated nuclei from non-releasers and releasers. **(E)** Summary graph from 4 independent experiments as in (D). **(F)** Gating and controls from left to right: isolated nuclei – PI – anti-Calnexin – anti-Gab2 – anti-Lamin.

Statistical analysis: Two-way ANOVA with multiple comparisons (post hoc test).

### Figure S5

**A**

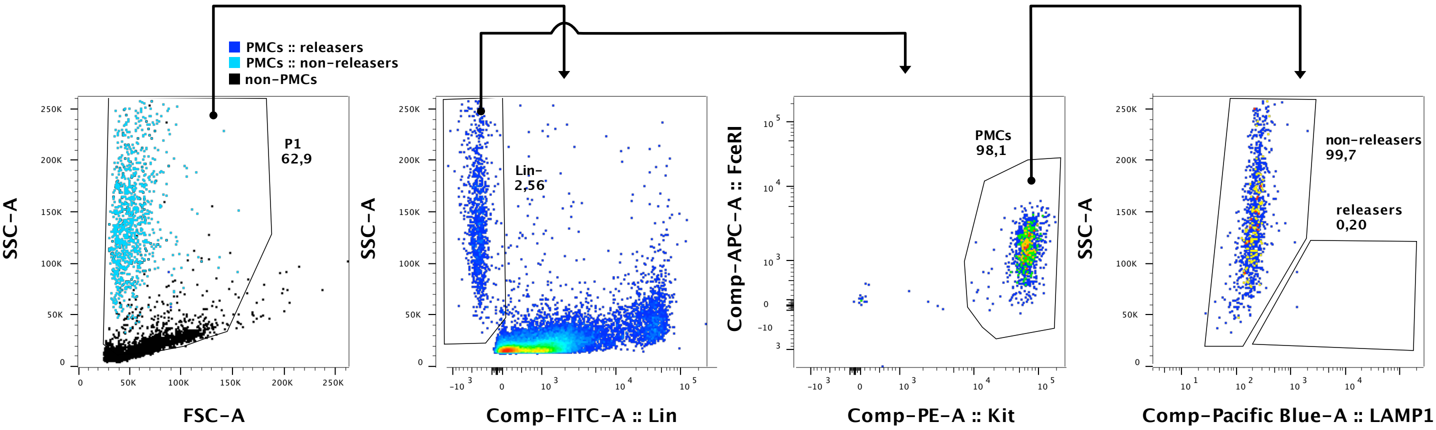


PMCs :: releasers
PMCs :: non-releasers
non-PMCs
P1 62,9
SSC-A
FSC-A
0 50K 100K 150K 200K 250K
Lin- 2,56
SSC-A
Comp-FITC-A :: Lin
$-10^3$ 0 $10^3$ $10^4$ $10^5$
PMCs 98,1
Comp-APC-A :: FceRI
Comp-PE-A :: Kit
$-10^3$ 0 $10^3$ $10^4$ $10^5$
non-releasers 99,7
releasers 0,20
SSC-A
Comp-Pacific Blue-A :: LAMP1
$10^1$ $10^2$ $10^3$ $10^4$


**B**

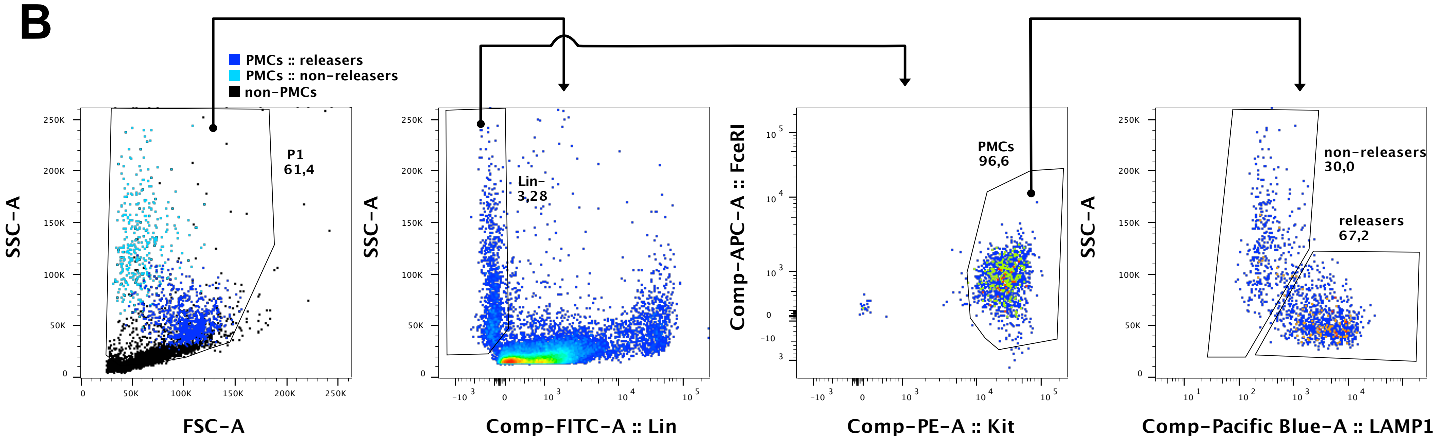


PMCs :: releasers
PMCs :: non-releasers
non-PMCs
P1 61,4
SSC-A
FSC-A
0 50K 100K 150K 200K 250K
Lin- 3,28
SSC-A
Comp-FITC-A :: Lin
$-10^3$ 0 $10^3$ $10^4$ $10^5$
PMCs 96,6
Comp-APC-A :: FceRI
Comp-PE-A :: Kit
$-10^3$ 0 $10^3$ $10^4$ $10^5$
non-releasers 30,0
releasers 67,2
SSC-A
Comp-Pacific Blue-A :: LAMP1
$10^1$ $10^2$ $10^3$ $10^4$

**Figure S5: Gating strategy and stimulation response of ex vivo peritoneal mast cells (PMCs).**

Cells from peritoneal lavage were incubated overnight with antigen-specific IgE (clone SPE-7, anti-DNP-HSA) and subsequently stimulated with DNP-HSA for 20 min or left untreated. Shown are representative FACS plots from one experiment.

**(A)** Unstimulated sample. **(B)** Stimulated sample.

PMCs were identified as $SSC^{med-hi}$ $Lin^{-}$ $Fc\varepsilon RI^{+}$ $KIT^{+}$ cells. Releaser and non-releaser populations were defined by surface LAMP-1 expression.

FSC/SSC plots show morphological changes of the respective populations.

Color coding: dark blue – releasers ($LAMP\text{-}1^{+}$), light blue – non-releasers ($LAMP\text{-}1^{-}$), black – non-PMCs.

### Figure S6

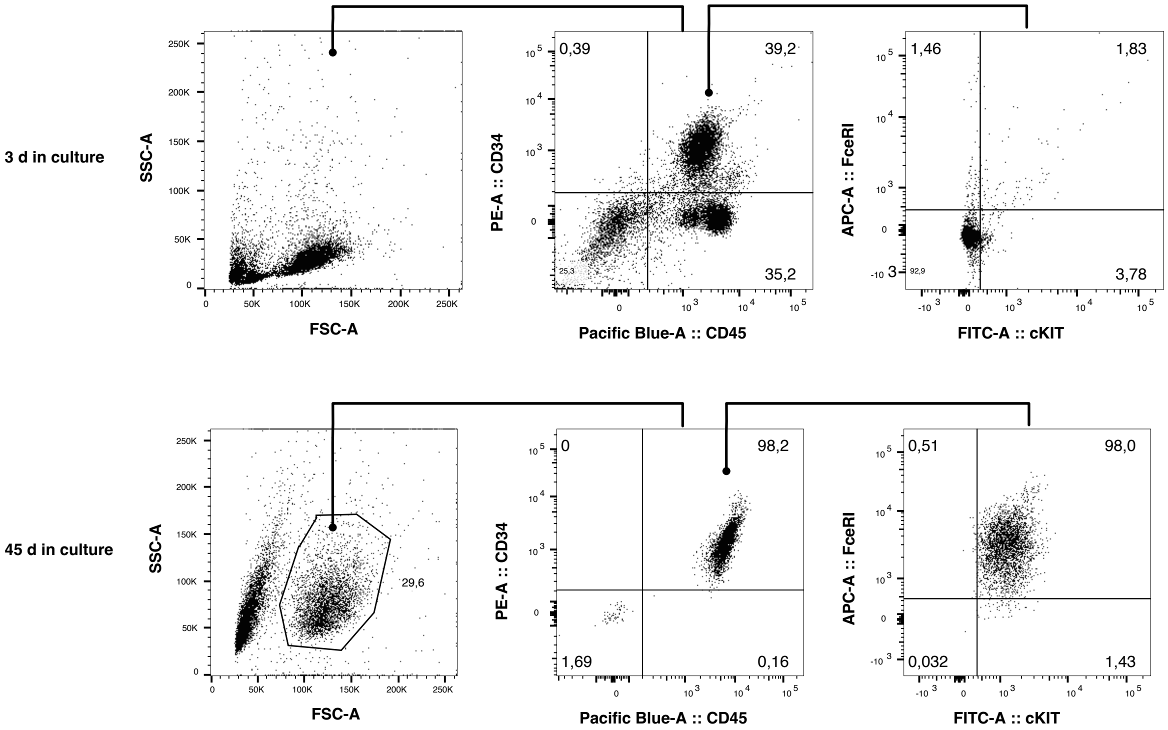

3 d in culture
SSC-A
250K
200K
150K
100K
50K
0
0
50K
100K
150K
200K
250K
FSC-A
PE-A :: CD34
0,39
39,2
25,3
35,2
$10^5$
$10^4$
$10^3$
0
0
$10^3$
$10^4$
$10^5$
Pacific Blue-A :: CD45
APC-A :: FceRI
1,46
1,83
92,9
3,78
$10^5$
$10^4$
$10^3$
0
$-10^3$
$-10^3$
0
$10^3$
$10^4$
$10^5$
FITC-A :: cKIT
45 d in culture
SSC-A
250K
200K
150K
100K
50K
0
29,6
0
50K
100K
150K
200K
250K
FSC-A
PE-A :: CD34
0
98,2
1,69
0,16
$10^5$
$10^4$
$10^3$
0
0
$10^3$
$10^4$
$10^5$
Pacific Blue-A :: CD45
APC-A :: FceRI
0,51
98,0
0,032
1,43
$10^5$
$10^4$
$10^3$
0
$-10^3$
$-10^3$
0
$10^3$
$10^4$
$10^5$
FITC-A :: cKIT

**Figure S6: Characterization of huPB-MCs during in vitro differentiation from $CD34^+$ precursors.**

Peripheral blood–derived mast cells (huPB-MCs) were generated by culturing human $CD34^+$ cells for 45 days under mast cell–promoting conditions.

**(A–B)** Representative flow cytometry analysis showing maturation over time.

**(A)** Day 3 after seeding: Cells were gated on size and granularity (FSC-A vs. SSC-A), followed by staining for CD45 and CD34. The majority of cells co-express CD45 and CD34, indicating undifferentiated hematopoietic progenitors.

**(B)** Day 45 of culture: Cells were again gated by FSC-A and SSC-A and stained for KIT and FcεRI. The vast majority of cells (>90%) express both surface markers, confirming differentiation into mast cells. Connecting lines indicate the progression of gated populations between plots.

Percentages shown within quadrants refer to the proportion of parent events. Marker combinations and fluorochromes are indicated on the axes.
